# Human Transcriptional Range for hepatocyte adaptation to culture

**DOI:** 10.64898/2026.11.26.769568

**Authors:** Yuichiro Higuchi, Shotaro Uehara, Yuki Suyama, Ikumi Fujita, Masakazu Fukuda, Hiroki Danno, Hiroyuki Kawagishi, Takako Hishiki, Makoto Suematsu, Yasunari Kanda, Hiroshi Suemizu

## Abstract

Culture-induced changes in human cells are typically evaluated against an initial or presumed ideal state, yet how such changes reflect adaptation to *in vitro* culture remains unclear. For primary human hepatocytes (PHHs), substantial inter-donor variation further complicates interpretation because even statistically significant changes from a donor-specific baseline may represent shifts within population-level human variation rather than departures beyond it. Here, we defined a Human Transcriptional Range (HTR) from 36 PHH donors as a population reference that complements differential-expression analysis and used it to interpret hepatocyte adaptation to *in vitro* culture. We used HepaSH cells, human hepatocytes expanded in humanized mouse livers, as a reproducible experimental system for time-resolved tracking of state transitions. Time-resolved analysis revealed a conserved attachment response, an early adaptive checkpoint and subsequent culture-condition-dependent transcriptional, metabolic and functional trajectories. Despite extensive remodeling, most gene-expression states remained within the PHH-derived transcriptional range, whereas only a restricted subset of genes persistently fell outside it. Thus, population-level human variation provides a quantitative context for interpreting differential expression during culture adaptation and other perturbations. Together, these findings show that hepatocyte adaptation to two-dimensional culture proceeds through coordinated state transitions rather than widespread loss of hepatocyte identity.

## Introduction

Experimental models are often judged by how well they represent “human” biology, yet human biology itself is not a single state. Individuals differ genetically, physiologically and environmentally, generating biological variation that cannot be represented by any single donor or reference sample. This raises a fundamental question for human extrapolation: should an experimental state be evaluated by its distance from a single reference, or by its position within the range of states observed across humans? A related question arises when living cells are transferred from their native tissue environment to culture. Cells remain viable, but their extracellular environment, cell–cell interactions and metabolic demands change abruptly. The resulting molecular and functional changes are commonly interpreted as loss of identity or dedifferentiation ^1–3^. Yet living cells are intrinsically adaptive and plastic, raising the possibility that at least part of the culture-induced response represents adaptation to a new environment rather than simple deterioration. Distinguishing adaptive remodeling from biologically incompatible departure therefore requires both a population-based reference and a temporal view of state transitions.

Primary human hepatocytes (PHHs) provide a stringent system in which to address these questions. PHHs retain a broad repertoire of liver-specific metabolic and regulatory functions ^4^, but show substantial inter-individual variation ^5^ and rapidly remodel after isolation and culture ^6,7^. Moreover, single-cell and spatial studies have revealed that hepatocytes occupy heterogeneous and spatially organized transcriptional states *in vivo* ^8,9^, further challenging the concept of a single canonical hepatocyte state. Conventional comparisons with an initial sample or individual donor therefore cannot determine whether culture-induced changes remain compatible with the transcriptional variation observed across humans.

Here, we established a Human Transcriptional Range from bulk RNA sequencing profiles of 36 independent cryopreserved PHH donors and used it to evaluate hepatocyte state transitions during culture. Hepatocytes derived from humanized livers (hereafter termed HepaSH ^10^) provided a reproducible experimental system for longitudinal analysis from suspension through attachment and prolonged culture under multiple conditions. By integrating transcriptomic trajectories with metabolomic and drug-metabolizing measurements, we asked how hepatocytes adapt to culture, how culture conditions shape those trajectories, and which changes remain within or persistently extend beyond population-level human transcriptional variation.

## Results

### Hepatocyte state-transition framework

Human hepatocytes undergo state transitions when removed from their native tissue environment and introduced into two-dimensional (2D) culture, but whether these changes represent progressive loss of hepatocyte identity or adaptive remodeling within human transcriptional variation remains unclear. We therefore established a framework that separates population-level transcriptional variation from temporal state transitions during culture (Fig. 1). The framework combines a static reference derived from the PHH donor population with a dynamic trajectory from suspension through attachment and prolonged culture, enabling cultured hepatocyte states to be evaluated relative to population-level PHH variation rather than against a single reference sample. To implement this framework, we used HepaSH cells generated from humanized mouse livers as an experimentally reproducible model that allows continuous sampling throughout cell adaptation to culture. HepaSH cells were analyzed before plating (Suspension), immediately after attachment (Day 0), and throughout culture under four independent medium conditions. Representative morphologies are shown in Extended Data Fig. 1a–d. HepaSH cells maintained typical hepatocyte morphology through Day 6 under all conditions. By Day 14, marked medium-dependent differences emerged: MIL cultures underwent extensive detachment, whereas WE cultures showed loss of hepatocyte morphology despite maintained attachment; CM and PWH maintained organized hepatocyte monolayers. ATP content transiently decreased after attachment and subsequently recovered in WE, CM and PWH, whereas MIL cultures showed progressive ATP loss (Extended Data Fig. 1e). Bulk RNA sequencing was performed across 330 samples, and 15,796 genes were retained after filtering of minimally expressed genes. Five Day 14 MIL samples showed markedly reduced sequencing depth, consistent with extensive cell detachment and ATP depletion (Supplementary Fig. 1 and Extended Data Fig. 1c, e); all 15 Day 14 MIL samples were therefore excluded from subsequent transcriptomic analyses. We next defined the PHH-derived transcriptional reference against which culture-induced state transitions were evaluated.

**Fig. 1.**
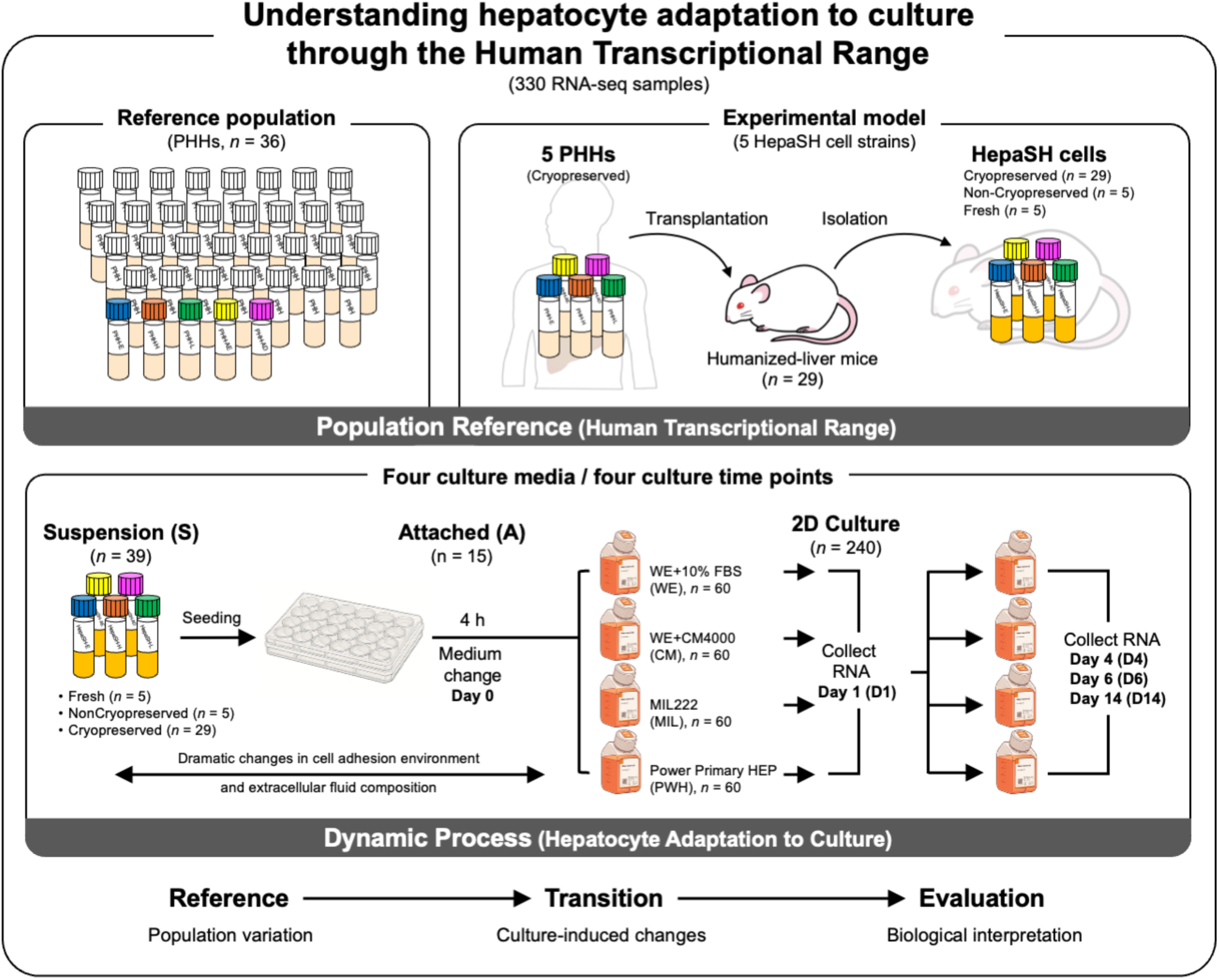
Experimental framework for hepatocyte state transitions relative to the Huma n Transcriptional Range. Overview of the study design. The Human Transcriptional Range was defined from bulk RNA sequencing profiles of cryopreserved PHHs from 36 independent donors. HepaSH cells generated from five of these donors using 29 humanized-liver mice were analyzed in suspension (S), 4 h after attachment (A, Day 0), and after 1, 4, 6 and 14 days of two-dimensional culture in four media: Williams’ E medium containing 10% fetal bovine serum (WE), Williams’ E medium supplemented with CM4000 (CM), MIL222 (MIL) and Cellartis Power Primary HEP medium (PWH). Suspension samples comprised fresh (Fr; n = 5), non-cryopreserved cold-preserved (NCp; n = 5) and cryopreserved (Cp; n = 29) HepaSH preparations; attached and prolonged-culture samples comprised 15 and 240 samples, respectively. In total, 330 RNA-sequencing samples were analyzed. Transcriptomic trajectories were integrated with metabolomic and cytochrome P450 activity analyses to relate population-level transcriptional variation to culture-induced state transitions. Detailed sample information is provided in Supplementary Table 1.

### Defining the Human Transcriptional Range

We first characterized the transcriptional relationships among 36 PHH donors and HepaSH cells sampled across sequential stages of adaptation to culture. Principal component analysis (PCA) revealed three major groupings (Fig. 2a). PHHs occupied a broad transcriptional landscape, whereas suspension HepaSH cells formed a compact cluster embedded within this space. Attachment induced a further shift, followed by divergence into medium-dependent states during culture. Hierarchical clustering independently reproduced these relationships (Fig. 2b). Adult and fetal marker analysis showed that HepaSH cells retained mature hepatocyte identity while displaying reduced inter-donor variation in lineage-associated gene expression (Fig. 2c).

**Fig. 2.**
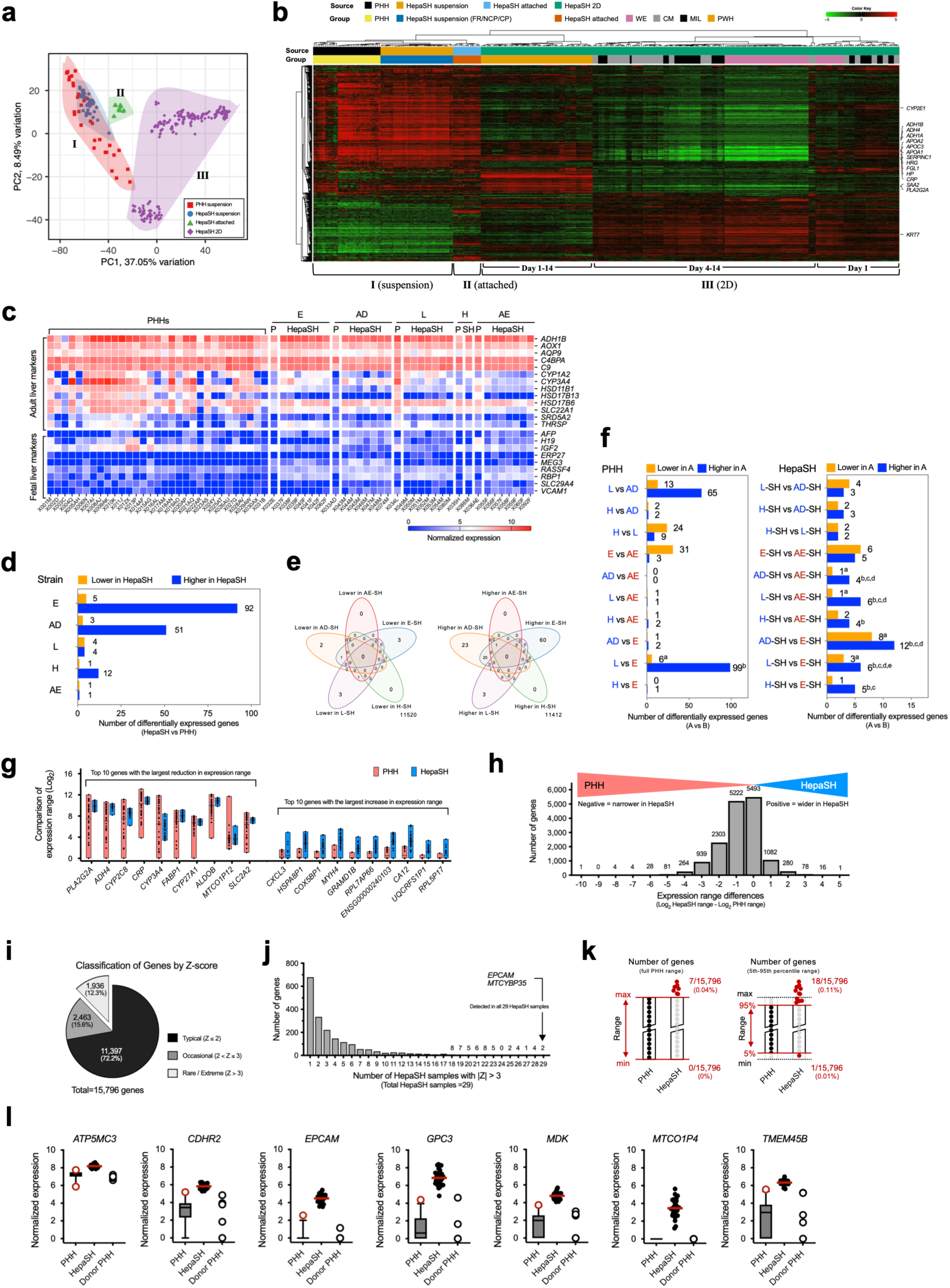
Defining the PHH-derived transcriptional reference of human hepatocytes. **a**, PCA of bulk RNA-sequencing profiles from PHHs (n = 36) and HepaSH cells in suspension (n = 39), after attachment (n = 15) and during 2D culture (n = 225). All Day 14 MIL samples were excluded after quality control (Source data Fig. 2a). **b**, Hierarchical clustering of the 1,000 most variable genes; groups I–III correspond to the principal sample groupings in a (Supplementary Table 2). **c**, Expression of representative adult and fetal liver markers in PHHs and cryopreserved HepaSH cells (Supplementary Table 3). **d**, **e**, Numbers (d, Supplementary Table 5, Source data Fig. 2d) and overlap (e) of differentially expressed genes (DEGs) in five donor-matched PHH–HepaSH comparisons. **f**, Numbers of DEGs in the ten pairwise comparisons among five PHH donors (Supplementary Table 6, Source data Fig. 2f left) or the corresponding HepaSH strains (Supplementary Table 7, Source data Fig. 2f right). DEGs in d–f were defined by FDR < 0.1 and absolute fold-change ≥ 2. **g**, Representative genes showing the largest differences in expression range between PHHs and HepaSH cells. **h**, Genome-wide distribution of differences in expression range, calculated as log2(HepaSH range) – log2(PHH range). **i**, Classification of HepaSH gene-expression Z scores relative to PHHs as typical (|Z| ≤ 2), occasional (2 < |Z| ≤ 3) or rare/extreme (|Z| > 3). **j**, Frequency of genes with |Z| > 3 across 29 cryopreserved HepaSH samples (Supplementary Table 8). **k**, Numbers of genes consistently outside the PHH minimum-to-maximum or 5^th^–95^th^ percentile ranges across all 29 samples (Supplementary Table 9). **l**, Expression profiles of the seven genes consistently above the PHH maximum in 31 reference PHHs, 29 HepaSH samples and the five donor PHHs used to generate HepaSH cells.

We next asked whether expansion in humanized livers altered donor identity. No differentially expressed genes (DEGs) were detected between sex-matched and sex-mismatched HepaSH cells, and expression of sex-associated genes reflected donor rather than host sex (Extended Data Fig. 2a, b). Donor-matched PHH–HepaSH comparisons identified transcriptional differences, but these were highly donor-specific, with no DEG shared across all five pairs (Fig. 2d, e). Consistent with this, pairwise comparisons among the five PHH donors yielded greater transcriptional variability than comparisons among the corresponding HepaSH strains (13.2 ± 25.6 versus 4.0 ± 2.7 DEGs per comparison; Fig. 2f). Thus, *in vivo* expansion constrained transcriptional variability without eliminating donor-specific identity.

Rather than evaluating HepaSH cells against a single reference sample, we next asked where their transcriptional states lay relative to population-level PHH variation. Genes such as *CYP3A4*, *CYP2C8*, *ADH4* and *ALDOB* showed broad expression ranges across PHHs but substantially narrower ranges in HepaSH cells, and genome-wide expression-range differences were strongly shifted toward reduced variability in HepaSH (Fig. 2g, h). We therefore defined a Human Transcriptional Range for each gene from the 36-donor PHH reference population. Repeated subsampling showed that coverage of both held-out PHHs and HepaSH increased with reference-population size and approached a plateau at larger donor numbers (Extended Data Fig. 3a, b). Z-score analysis showed that 11,397 genes (72.2%) were typical (|Z| ≤ 2), whereas 1,936 (12.3%) were rare or extreme (|Z| > 3; Fig. 2i). Extreme values were usually confined to one or a few HepaSH samples (Fig. 2j). Using the PHH minimum-to-maximum range, only seven genes were consistently above the upper limit and none below the lower limit (Fig. 2k, l). Even using the 5th–95th percentile interval, only 19 of 15,796 genes consistently fell outside the PHH range across all 29 HepaSH samples (Fig. 2k). These results indicate that human hepatocytes expanded in humanized mouse livers overwhelmingly occupy transcriptional states within the range observed across PHH donors.

Finally, we tested whether this relationship depended on preservation. Fresh, non-cryopreserved cold-preserved and cryopreserved HepaSH cells showed highly similar global transcriptomic profiles, with no DEGs across the five donor-matched strains (Extended Data Fig. 4a). The number of genes above the PHH upper range progressively decreased from 101 in fresh cells to 49 after cold preservation and 7 after cryopreservation (Extended Data Fig. 4b, c), indicating that preservation primarily compressed the extremity of HepaSH states rather than fundamentally altering hepatocyte identity. Representative genes involved in mitochondrial respiration, polarity, specialized metabolism and adaptive growth showed preservation-dependent attenuation, with some samples remaining above the PHH range (Extended Data Fig. 4d and Supplementary Table 11). Having established the PHH-derived transcriptional reference, we next examined the earliest transition from suspension to adherent culture.

### Attachment initiates state transition

To characterize the attachment transition, HepaSH cells from five donors were compared before plating and 4 h after attachment. All strains attached efficiently and formed adherent populations by Day 0 (Fig. 3a). Transcriptome-wide analysis revealed a coordinated shift from suspension to attachment, with reduced metabolic and homeostatic programs accompanied by activation of stress-, adhesion- and adaptation-associated pathways (Fig. 3b). Differential-expression analysis showed a strongly asymmetric response: 95–115 genes were induced after attachment in each donor, whereas only 1–4 genes were reduced (Fig. 3c). Despite donor-specific variation, 43 genes were upregulated in all five HepaSH strains and none were commonly downregulated (Fig. 3d), defining a conserved attachment-induced program. These genes were enriched for adhesion, cytoskeletal remodeling, stress and inflammatory responses (Fig. 3e), and transcription-factor analysis implicated coordinated activation of stress- and inflammatory-response networks together with remodeling of hepatocyte regulatory programs (Fig. 3f). Thus, attachment was characterized predominantly by activation of a conserved transcriptional program rather than widespread transcriptional repression. We next asked whether this transition remained within the PHH-derived transcriptional reference. Most genes remained within transcriptional regions commonly observed across PHHs, whereas rare or extreme deviations were generally restricted to a subset of attached samples (Fig. 3g, h). Against the full PHH minimum-to-maximum range, 133 genes were consistently above the PHH maximum and only three were below the minimum (Fig. 3i). Notably, 31 of the 43 genes in the conserved attachment-induced program also exceeded the PHH upper limit (Fig. 3j), indicating that much of the shared attachment response represented a reproducible culture-associated state not observed across the 36 PHH donors. The above-range genes were concentrated in adhesion, cytoskeletal, inflammatory, stress and growth-factor programs, whereas only *MPC1*, *PROX1* and *CPN2* were consistently below the PHH minimum (Fig. 3k). Together, these findings identify attachment as the first conserved hepatocyte state transition: most of the transcriptome remained within population-level PHH variation, while a focused and reproducible adaptive program extended beyond the Human Transcriptional Range.

**Fig. 3.**
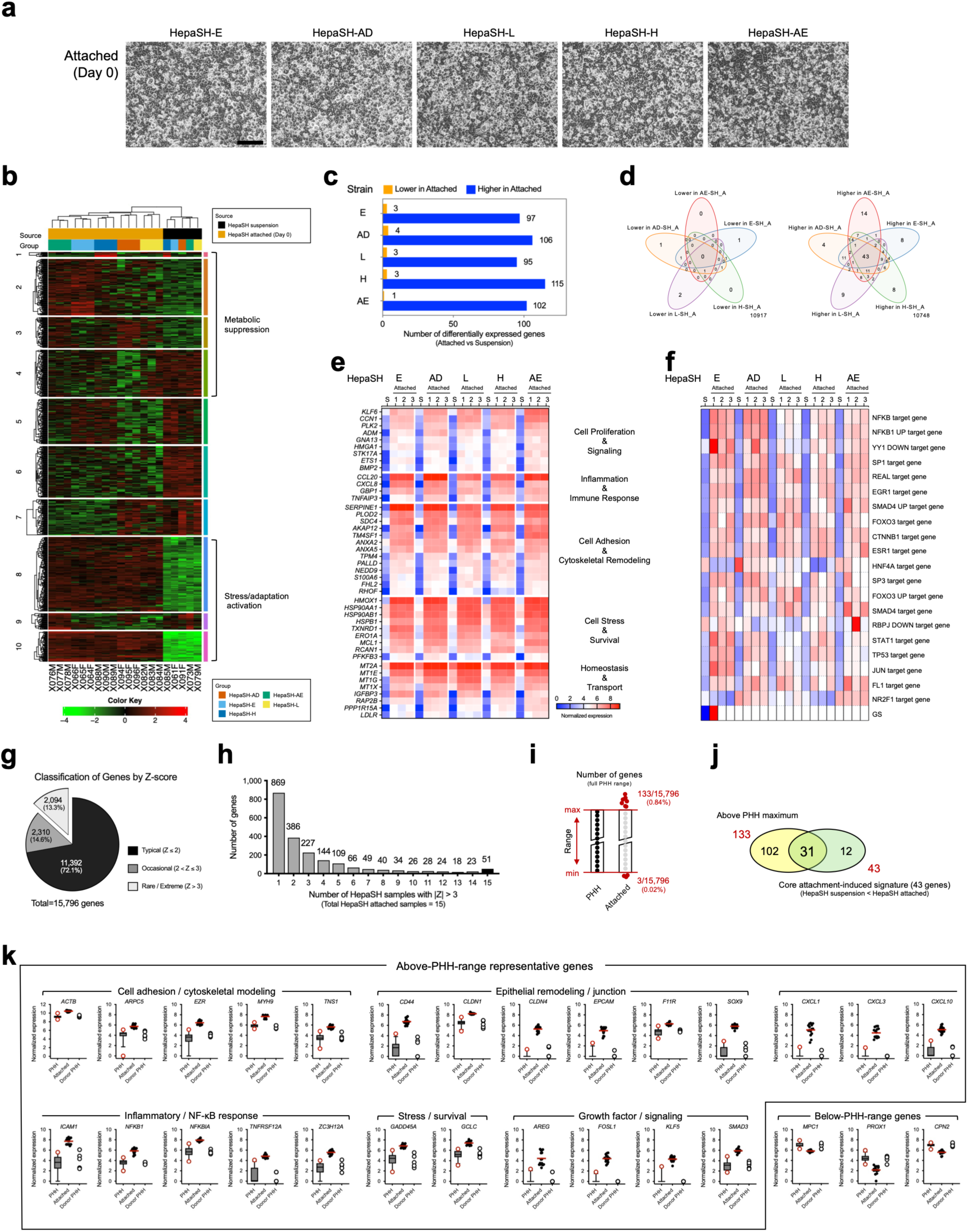
Attachment initiates a conserved hepatocyte state transition. **a**, Representative phase-contrast images of five HepaSH donor strains 4 h after seeding (Attached, Day 0). Scale bar, 200 µm. **b**, Heatmap of the 1,000 most variable genes across suspension and attached HepaSH cells, with major clusters annotated by Gene Ontology terms (Supplementary Table 12). **c, d,** Numbers (c) and overlap (d) of differentially expressed genes (DEGs) in five donor-matched suspension–attached comparisons. DEGs were defined by FDR < 0.1 and absolute fold-change ≥ 2. Forty-three genes were commonly upregulated and none were commonly downregulated (Supplementary Table 13). **e**, Expression of the 43-gene core attachment-induced signature, grouped by biological function (Supplementary Table 14). **f**, Transcription-factor target enrichment associated with the conserved attachment response. **g**, Classification of attached-cell expression values relative to PHH reference as Typical (|Z| ≤ 2), Occasional (2 < |Z| ≤ 3), or Rare/Extreme (|Z| > 3). **h**, Frequency of genes with |Z| > 3 across 15 attached HepaSH samples; 51 genes exceeded this threshold in all samples (Supplementary Table 15). **i**, Numbers of genes consistently above the PHH maximum (133) or below the PHH minimum (3) (Supplementary Table 16). **j**, Overlap between genes above the PHH maximum and the 43-gene attachment-induced signature (Supplementary Table 17). **k**, Representative out-of-range genes grouped by biological function. Among the conserved attachment-induced genes, 31 exceeded the PHH upper limit; *MPC1*, *PROX1* and *CPN2* were consistently below the PHH minimum.

### Media redirect early adaptation

Before examining medium-dependent transcriptional responses, we assessed metabolic changes during the first 24 h after attachment in WE medium. Attachment transiently reduced Atkinson energy charge, followed by recovery during the subsequent 24 h, together with reorganization of adenylate and central-carbon metabolite pools (Extended Data Fig. 5). Thus, the earliest transition to culture was accompanied by rapid metabolic adaptation. We next characterized the early culture-adaptation transition by comparing attached HepaSH cells with cells cultured for 1 day in WE, CM, MIL or PWH. Principal component analysis showed that the compact attached-cell cluster separated into distinct medium-dependent transcriptional states by Day 1, with PWH forming the most clearly separated trajectory (Fig. 4a). Clustering likewise revealed both shared and medium-selective transcriptional programs (Fig. 4b), indicating that medium composition redirected early hepatocyte adaptation rather than simply altering the magnitude of a common response. Despite this divergence, a conserved Day 1 program emerged across all four media. Differential-expression analysis identified 227 genes commonly downregulated and 39 commonly upregulated relative to the attached state (Fig. 4c–e). Downregulated genes were enriched in mature hepatic functions, including xenobiotic, intermediary and mitochondrial metabolism, whereas upregulated genes were associated with cytoskeletal, adhesion and remodeling programs (Fig. 4f). Consistent with these changes, transcription-factor analysis indicated attenuation of hepatocyte regulatory programs together with activation of stress- and adaptation-associated networks (Fig. 4g). We next positioned these Day 1 states relative to the Human Transcriptional Range. The extent of departure differed markedly among media: WE showed 98 genes below and 327 above the PHH range, whereas PWH showed the fewest deviations, with 30 below and 101 above (Fig. 4h). Across all four media, 15 genes were consistently below the PHH minimum and 36 were consistently above the PHH maximum (Fig. 4i). We then asked how strongly the conserved Day 1 transcriptional response overlapped with shared HTR departure. Only six of the 227 commonly downregulated genes overlapped with the 15 genes consistently below the HTR, whereas eight of the 39 commonly upregulated genes overlapped with the 36 genes consistently above it (Fig. 4j). Thus, conserved differential expression and common HTR departure showed only limited overlap. Of these 14 genes, 13 were within the HTR in the attached state and crossed the range boundary by Day 1; *S100A6* was already above the range before culture initiation (Fig. 4k). Together, these findings show that culture initiation induces a conserved transcriptional program superimposed on medium-dependent trajectories, while only a restricted subset of changes produces a shared departure beyond population-level PHH transcriptional variation.

**Fig. 4.**
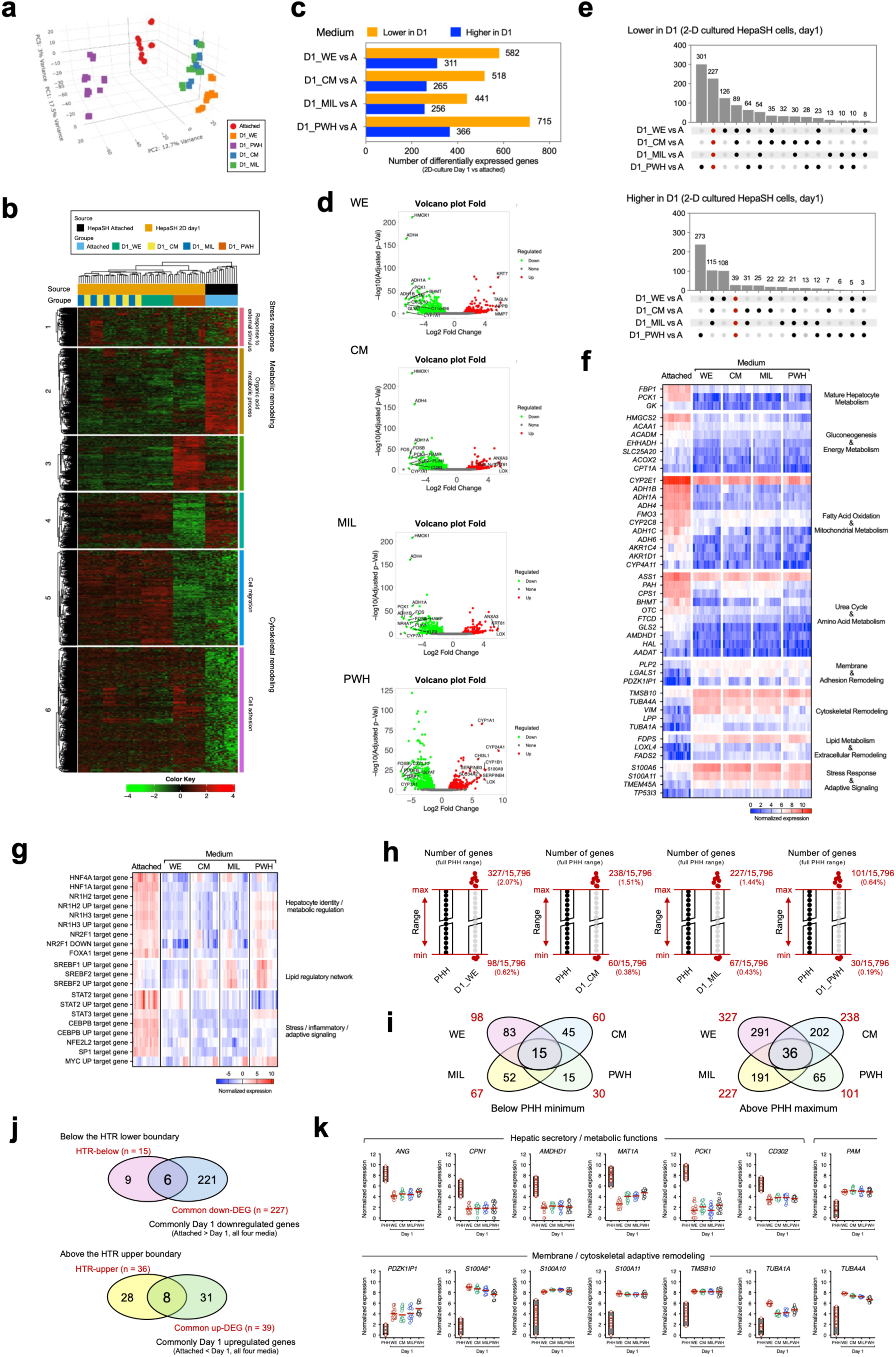
Culture conditions redirect early hepatocyte adaptation. **a**, PCA of attached HepaSH cells and cells cultured for 1 day in WE, CM, MIL or PWH medium. **b**, Heatmap of the 2,500 most variable genes across attached and Day 1 cells, with representative Gene Ontology terms (Supplementary Table 18). **c, d,** Numbers (c, Supplementary Table 19) and volcano plots (d) of differentially expressed genes (DEGs) at Day 1 relative to the attached state. DEGs were defined by FDR < 0.1 and absolute fold-change ≥ 2. **e**, Overlap of Day 1 DEGs across the four media; 227 genes were commonly downregulated and 39 were commonly upregulated. **f**, Representative genes comprising the conserved Day 1 response. **g**, Transcription-factor target enrichment associated with the common Day 1 response. **h**, Numbers of genes above the PHH maximum or below the PHH minimum in each medium (Supplementary Table 20). **i**, Overlap of out-of-range genes across media; 36 genes were above and 15 below the Human Transcriptional Range in all four conditions. **j**, Overlap between common Day 1 DEGs and genes commonly outside the Human Transcriptional Range. Six downregulated and eight upregulated genes met both criteria (Supplementary Table 21). **k**, Expression profiles of these 14 genes. Thirteen were within the Human Transcriptional Range in the attached state and crossed the range boundary by Day 1; *S100A6* was already above the range before Day 1, as indicated by the asterisk.

### Early programs persist during culture

The largest transcriptional displacement occurred between the attached state and Day 1 in all three media (Fig. 5a). This early culture-adaptation transition established the core program that persisted during prolonged culture. Subsequent trajectories were medium dependent: WE continued to shift throughout culture, CM partially stabilized at later time points, and PWH established a comparatively stable state after Day 1. Consistent with these trajectories, additional differentially expressed genes accumulated in WE and CM, whereas fewer changes emerged in PWH (Fig. 5b,c). Transient and late-emerging responses were largely medium specific, with little overlap among WE, CM and PWH (Fig. 5d,e). By contrast, persistent transcriptional programs were strongly conserved across media. A total of 179 genes remained downregulated and 15 remained upregulated from Day 1 through Day 14 in all three conditions (Fig. 5f). A smaller delayed program emerged after Day 4, comprising 31 commonly downregulated and 10 commonly upregulated genes that remained altered through Day 14 (Fig. 5g). We next asked when the persistent long-term program was established. At Day 1, 286 genes were commonly downregulated and 31 commonly upregulated across WE, CM and PWH (Fig. 5h). All 179 persistently downregulated genes were contained within the common Day 1 downregulated set, and all 15 persistently upregulated genes were contained within the corresponding Day 1 upregulated set (Fig. 5i). Thus, the transcriptional program that persisted through prolonged culture was already established within the first 24 h after plating. Subsequent culture predominantly maintained, amplified or selectively extended this early adaptive state rather than generating an entirely new program. Because prolonged culture was accompanied by marked morphological remodeling, we also examined epithelial–mesenchymal transition (EMT)-associated transcriptional changes. Hallmark analysis showed the strongest EMT-associated signal in WE, a weaker response in PWH and limited evidence in CM (Extended Data Fig. 6). However, epithelial markers were not uniformly lost, indicating medium-dependent EMT-associated remodeling rather than complete epithelial-to-mesenchymal conversion. These findings identify Day 1 as a major adaptive checkpoint from which distinct medium-dependent trajectories evolve around a conserved early transcriptional program.

**Fig. 5.**
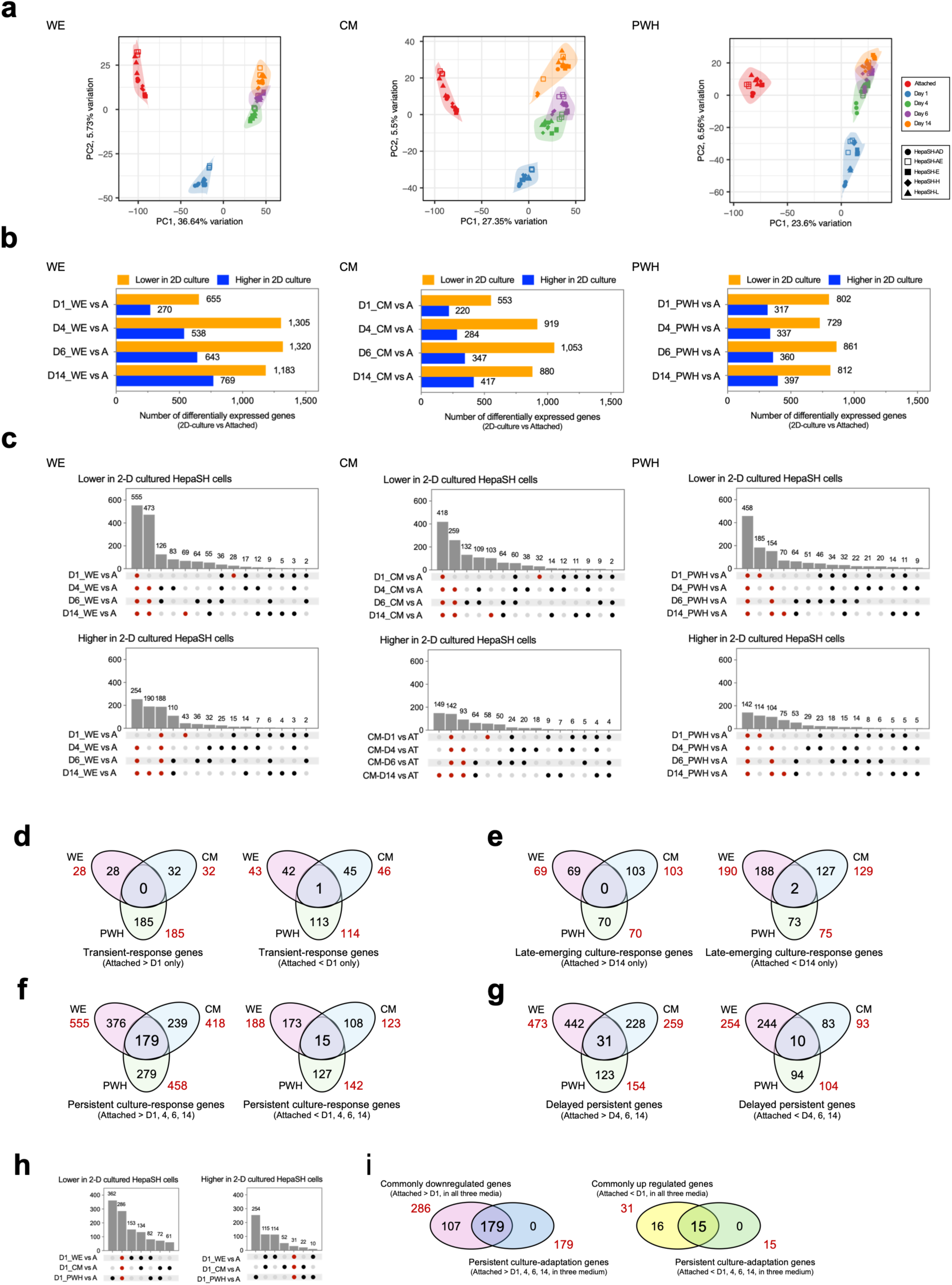
Early adaptive programs persist during prolonged culture. **a**, PCA of HepaSH cells cultured for up to 14 days in WE, CM or PWH medium. **b**, Numbers of differentially expressed genes (DEGs) relative to attached cells across Days 1, 4, 6 and 14. DEGs were defined by FDR < 0.1 and absolute fold-change ≥ 2 (Supplementary Table 22-24). **c**, Overlap of genes persistently regulated throughout Days 1–14 within each medium. **d**, Transient-response genes, defined as DEGs detected only on Day 1 (Supplementary Table 25). **e**, Late-emerging genes, defined as DEGs detected only on Day 14(Supplementary Table 26). **f**, Overlap of persistently regulated genes across media; 179 genes were commonly downregulated and 15 commonly upregulated throughout Days 1–14(Supplementary Table 27). **g**, Delayed-persistent genes, defined as unchanged on Day 1 but differentially expressed from Days 4–14; 31 downregulated and 10 upregulated genes were shared across all three media(Supplementary Table 28). **h**, Overlap of common Day 1 DEGs across WE, CM and PWH; 286 genes were downregulated and 31 upregulated (Supplementary Table 29). **i**, Relationship between the common Day 1 response and persistent long-term programs. All 179 persistently downregulated genes were contained within the 286-gene common Day 1 set, and all 15 persistently upregulated genes were contained within the corresponding 31-gene set (Supplementary Table 30).

### Culture adaptation remains within HTR

We next asked whether the extensive transcriptional remodeling observed during prolonged culture represented sustained departure beyond population-level PHH variation. The extent of out-of-range expression differed among media, with WE showing the greatest deviation, CM an intermediate pattern and PWH the fewest out-of-range genes (Fig. 6a). Nevertheless, the overwhelming majority of the 15,796 analyzed genes remained within the Human Transcriptional Range under all conditions, indicating that sustained transcriptional remodeling did not produce broad displacement from the PHH-derived reference. To identify culture-associated deviations independent of medium composition, we examined genes that remained outside the HTR from Day 1 through Day 14 in WE, CM and PWH. Only 18 genes remained consistently above the PHH maximum and five remained below the PHH minimum across all three media (Fig. 6b, c). The above-range genes were associated with stress, inflammatory, cytoskeletal and metabolic remodeling, whereas the below-range genes included hepatic metabolic and homeostatic functions. Notably, this persistent set included *PFKP* and *PKM* above the HTR and *MPC1* and *PCK1* below it, linking long-term transcriptional adaptation to central carbon metabolism. We then compared persistent HTR departure with the long-term differentially expressed programs defined in Fig. 5. Only three of the 15 persistently upregulated genes—*PAM*, *S100A11* and *TMSB10*—also remained above the PHH maximum across all three media, whereas only *PCK1* among the 179 persistently downregulated genes remained below the PHH minimum (Fig. 6d). Thus, persistent differential expression and persistent departure beyond the Human Transcriptional Range were largely distinct properties. Together, these findings show that long-term culture adaptation occurs predominantly within population-level PHH transcriptional variation, with only a restricted set of genes adopting medium-independent states that remain persistently outside the HTR.

**Fig. 6.**
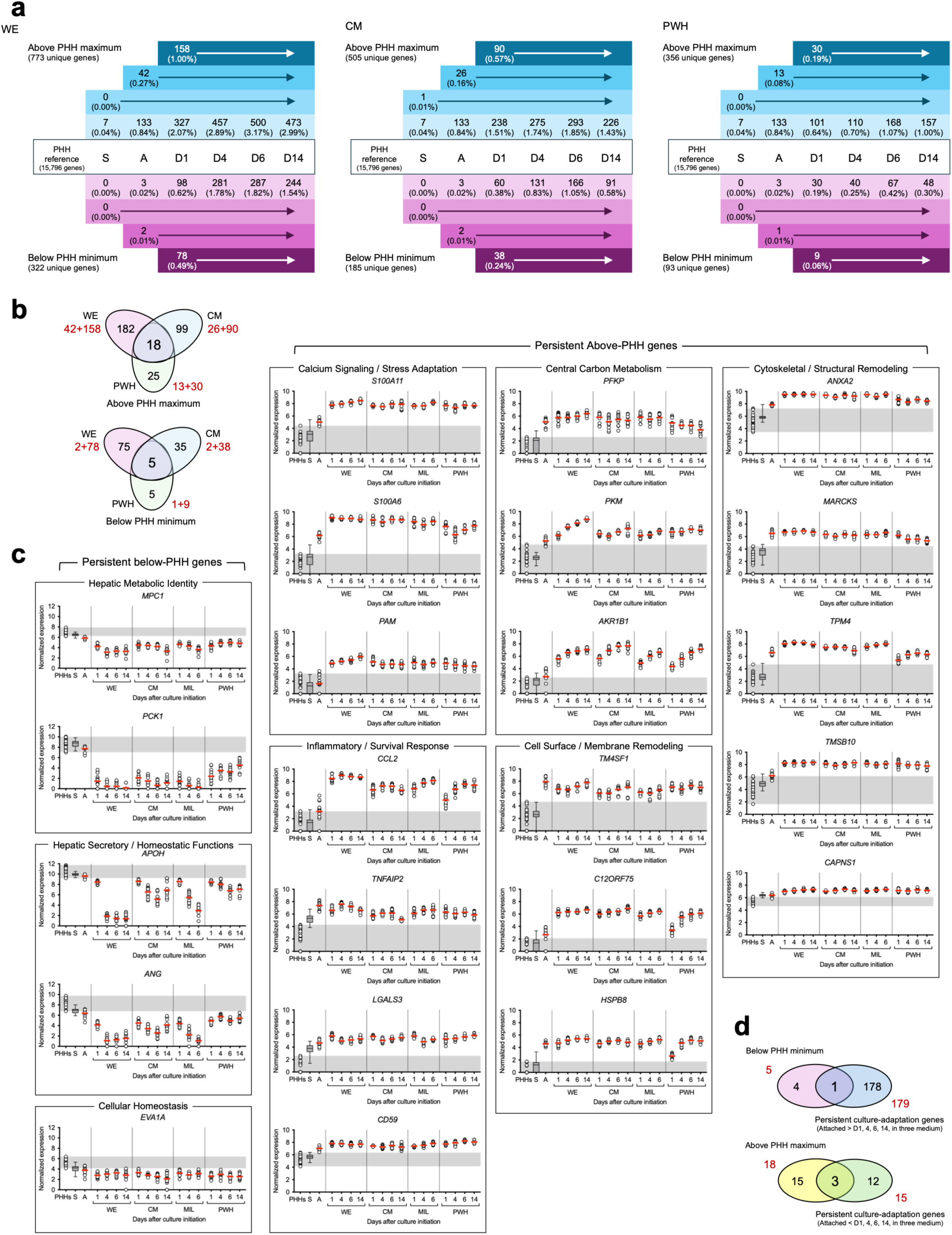
Most culture-adaptive remodeling remains within the Human Transcriptional Range. **a**, Numbers of genes above the PHH maximum or below the PHH minimum from suspension through attachment and Days 1, 4, 6 and 14 in WE, CM and PWH media (Supplementary Table 31). **b**, Overlap of genes persistently outside the Human Transcriptional Range from Days 1–14 across the three media. Eighteen genes remained above and five below the PHH range in all three conditions. **c**, Expression trajectories of these 23 persistent out-of-range genes across the complete culture course. Expression is shown from suspension (S) and attachment (A) through Days 1, 4, 6 and 14. **d**, Overlap between persistently differentially expressed genes and persistent HTR departures. Three of 15 persistently upregulated genes (*PAM*, *S100A11* and *TMSB1*0) and one of 179 persistently downregulated genes (*PCK1*) also remained outside the HTR across all three media Supplementary Table 32).

### Early adaptation remodels metabolism

We next asked whether culture-associated transcriptional changes were accompanied by corresponding metabolic remodeling during the transition from suspension through attachment and the first 24 h of culture in WE medium. Among the persistent HTR departures identified in Fig. 6, *PFKP* and *PKM* increased in expression, whereas *PCK1* and *MPC1* decreased. These changes were accompanied by redistribution of central-carbon metabolites (Fig. 7a). Glucose 6-phosphate, fructose 6-phosphate and phosphoenolpyruvate declined during the first 24 h, whereas fructose 1,6-bisphosphate increased; pyruvate and lactate rose rapidly after attachment and remained elevated. Thus, early adaptation involved coordinated remodeling of glycolytic, gluconeogenic and mitochondrial pyruvate-associated programs. Nitrogen metabolism was also altered. Expression of the urea-cycle genes *CPS1*, *OTC*, *ASS1* and *ARG1* decreased between suspension and Day 1 (Fig. 7b). Citrulline and ornithine increased transiently after attachment and subsequently declined, whereas arginine increased by Day 1. The discordant arginine response indicates that metabolite abundance was not determined solely by transcription of the canonical urea cycle. Together, these data show that early transcriptional adaptation was accompanied by measurable reorganization of central-carbon and nitrogen metabolism.

**Fig. 7.**
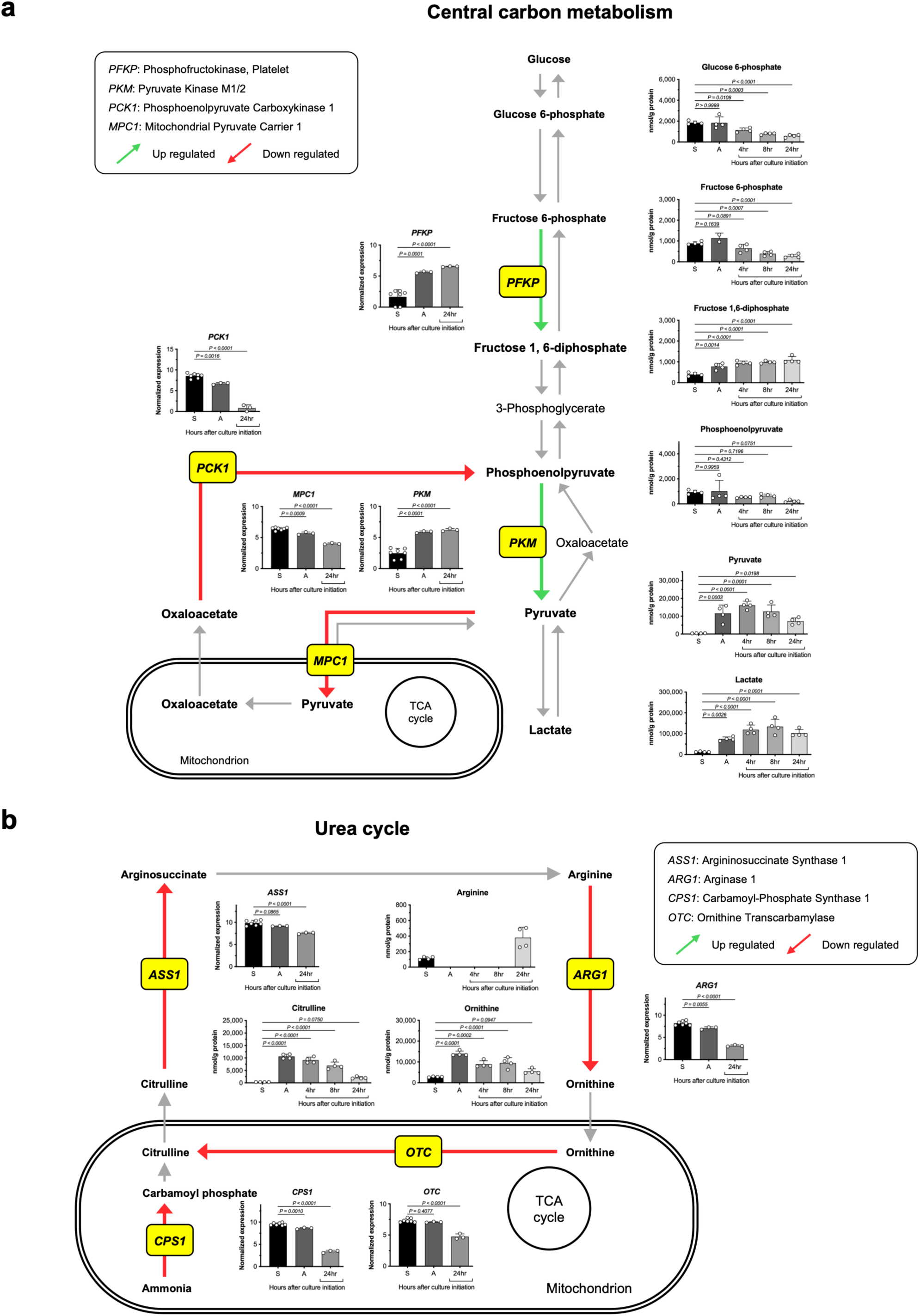
Early culture adaptation coordinates transcriptional and metabolic remodeling. a, b, Integrated transcriptomic and metabolomic maps of central carbon metabolism (a) and urea-cycle metabolism (b) during the transition from suspension through attachment and the first 24 h of culture in WE medium. In a, *PFKP* and *PKM* increased in expression, whereas *PCK1* and *MPC1* decreased. In b, *CPS1*, *OTC*, *ASS1* and *ARG1* decreased in expression. Metabolomic data are mean ± s.d. with individual values from four replicate cultures per state prepared from HepaSH strain E (n = 4 wells). Transcriptomic data are mean ± s.d. with individual values from cryopreserved suspension samples (n = 7) and replicate cultures collected after attachment or 24 h of culture (n = 3 wells per state), all derived from strain E. Statistical significance was assessed by ordinary one-way ANOVA followed by Dunnett’s multiple-comparisons test against the suspension state; multiplicity-adjusted P values are shown.

### Culture conditions shape drug metabolism

We next asked whether culture-adapted HepaSH cells retained specialized xenobiotic-metabolizing functions. Drug-metabolizing capacity was assessed using a 14-substrate cocktail from suspension through attachment and up to 14 days of culture (Fig. 8). Thirteen metabolic reactions yielded evaluable apparent intrinsic clearance (CLint) values under at least one condition; testosterone 6β-hydroxylation was not reliably estimable. The resulting activities followed strongly medium-dependent and reaction-specific trajectories. In WE, most activities declined during prolonged culture. CM partially restrained this decline and maintained several reactions at measurable levels, whereas MIL supported multiple activities through Day 6 but could not be evaluated at Day 14 because of extensive cell detachment (Extended Data Fig. 7). PWH provided the broadest long-term maintenance of drug-metabolizing capacity. Granisetron 7-hydroxylation and phenacetin *O*-deethylation were strongly maintained, chlorzoxazone 6-hydroxylation increased during culture, and nifedipine oxidation and astemizole *O*-demethylation remained readily measurable through Day 14. Several other reactions were also retained, although CYP2A6- and CYP2C19-associated activities were frequently not estimable and T5 N-oxidation declined. Thus, even under the most supportive condition, functional preservation was selective rather than uniform across metabolic reactions. Comparison with an independent transcriptomic experiment using the same donor-derived HepaSH strain showed both concordant and divergent relationships between CYP gene expression and metabolic activity (Extended Data Fig. 8). In PWH, *CYP1A1*, *CYP1A2* and *CYP3A4* expression broadly paralleled the corresponding activities, whereas CYP2E1-associated activity increased despite reduced *CYP2E1* transcript abundance, and T5 N-oxidation declined despite relatively stable *CYP3A5* expression. Because CLint was inferred from monitored probe-metabolite formation and these reactions are not necessarily exclusive to individual CYP isoforms, direct correspondence between transcript abundance and metabolic activity was not expected.

**Fig. 8.**
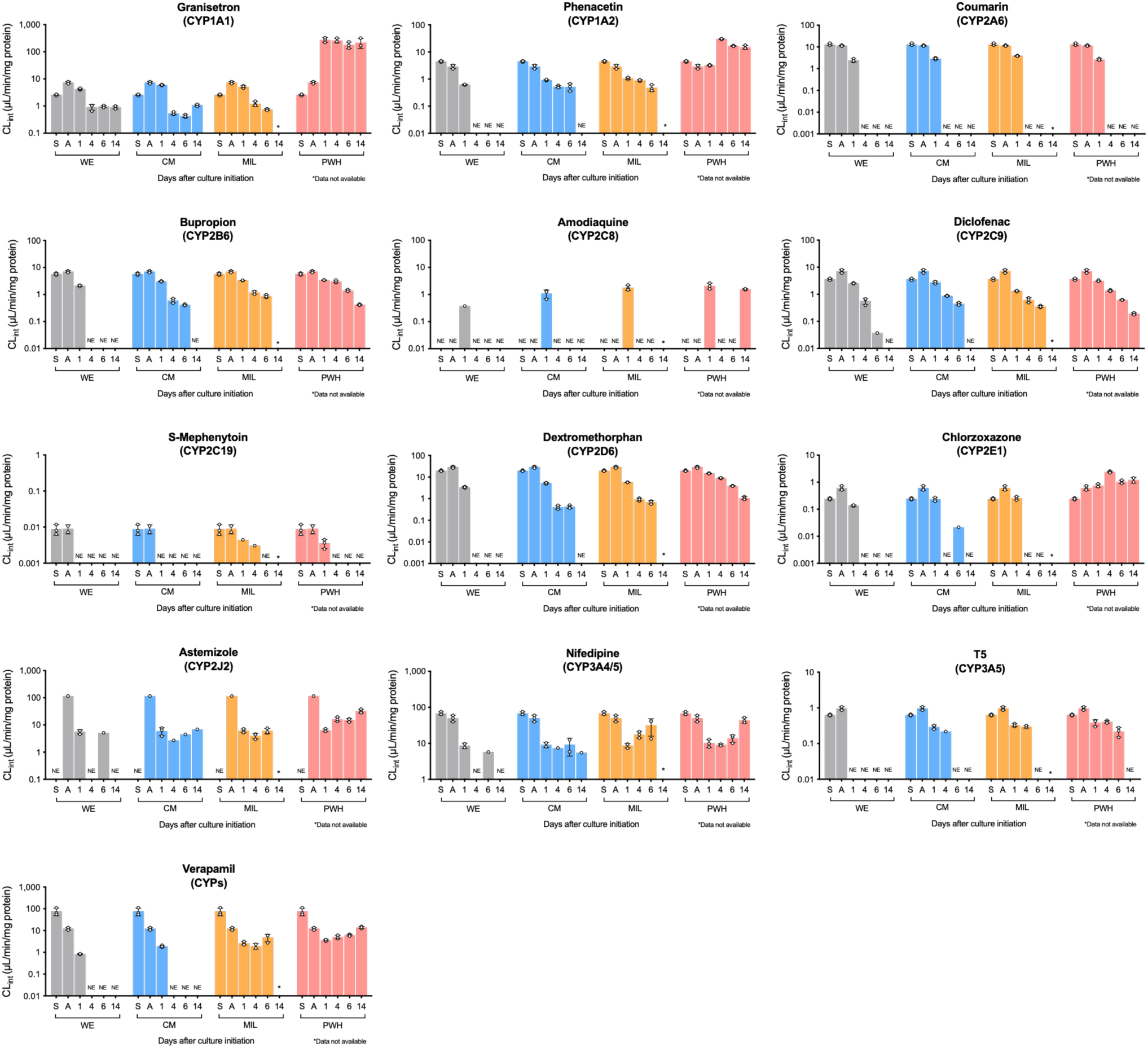
Culture conditions determine long-term drug-metabolizing capacity. Drug-metabolizing capacity was assessed in triplicate in HepaSH strain E using a 14-substrate cocktail before plating (Suspension; S), after attachment (A), and after 1, 4, 6 or 14 days of culture in WE, CM, MIL or PWH medium. Apparent intrinsic clearance (CLint) was estimated from time-dependent probe-metabolite formation and expressed as µL/min/mg protein. Thirteen evaluable metabolic reactions are shown; testosterone 6β-hydroxylation was not reliably estimable. CLint values represent apparent clearance through the monitored metabolic reaction rather than total parent-substrate clearance. Estimates were reported when based on at least three quantifiable post-initiation time points, a negative regression slope and R² ≥ 0.64; values failing these criteria were classified as not estimable (NE). Data are mean ± s.d. of evaluable replicates with individual values shown; replicate numbers may differ because of the CLint acceptance criteria. Day 14 MIL data were unavailable because extensive cell detachment left insufficient cells for activity measurements (Extended Data Fig. 7).

Together, these findings show that extensive culture adaptation does not necessarily abolish specialized hepatocyte function; rather, culture conditions determine which drug-metabolizing activities are retained, enhanced or lost, with PWH supporting the broadest repertoire of measurable CYP-associated metabolic activities during prolonged culture.

## Discussion

The present study establishes a population-based framework for interpreting how human hepatocytes adapt to culture. Rather than asking only whether cultured cells preserve their initial state, the Human Transcriptional Range (HTR) asks whether culture-adapted states remain within the transcriptional variation observed across human donors. Applying this framework showed that adaptation to two-dimensional culture proceeds through coordinated state transitions rather than generalized transcriptional collapse. Extensive remodeling was common, but persistent departure beyond the PHH-derived range was confined to a limited subset of genes. Thus, culture-induced change and departure beyond population-level human variation are related but distinct properties.

Primary hepatocytes in conventional monolayer culture have long been described as undergoing dedifferentiation because of altered morphology, reduced liver-enriched gene expression and progressive loss of specialized functions ^6,11^. Recent multi-omic analyses have reinforced this view; for example, Dall *et al*. reported extensive transcriptomic and proteomic rewiring within 24 h of two-dimensional culture in primary mouse hepatocytes, together with reduced transcriptional heterogeneity and loss of zonation-associated features ^7^. Human hepatocytes, however, present an additional problem because substantial donor-to-donor variation makes any single PHH preparation an incomplete universal reference ^12^. Differential-expression and population-range analyses therefore address different questions: the former measures change from a selected starting state, whereas the latter asks where the resulting state lies relative to human population-level variation.

Spatial studies further show that human hepatocytes do not occupy a single canonical transcriptional state *in vivo* ^9^. The HTR complements such spatial atlases by providing an operational population reference for isolated hepatocytes, but it should not be interpreted as a complete physiological range for the intact human liver. Values within the HTR are not necessarily optimal *in vivo*, nor do values outside it alone indicate pathology. Repeated subsampling showed diminishing gains in coverage as reference-population size increased, supporting the 36-donor HTR as a practical reference for the hepatocyte states examined here (Extended Data Fig. 3). Because it is derived from bulk RNA sequencing of cryopreserved PHHs, the HTR integrates rather than resolves zonation, cellular subpopulations and procurement-related effects. Across five donor-derived HepaSH strains, expansion in humanized mouse livers produced a compact and reproducible transcriptional state that remained largely embedded within this PHH-defined landscape. This reproducibility enabled longitudinal analysis across defined donors and culture conditions, allowing medium-dependent trajectories to be distinguished from donor-to-donor variability.

The first experimentally captured transition was the attachment transition. Within hours, HepaSH cells reproducibly activated adhesion, cytoskeletal, inflammatory and stress-response programs, consistent with abrupt removal from native tissue architecture and exposure to an artificial extracellular matrix. Extracellular-matrix composition and mechanical context are known to influence hepatocyte signaling, polarity and differentiation ^13,14^, and early structural remodeling has also been observed in cultured primary mouse hepatocytes ^7^. More complex systems, such as human periportal assembloids that reconstruct selected cellular and architectural features of liver tissue ^15^, address the opposite problem by restoring tissue context. Our results show that when this context is removed, mature hepatocytes do not simply decay toward a single dedifferentiated state; instead, they enter a reproducible adaptive program.

The early culture-adaptation transition from attachment to Day 1 emerged as a major adaptive checkpoint. Whereas attachment predominantly engaged structural and stress-responsive programs, the first 24 h involved broader attenuation of mature hepatic metabolic functions and divergence into medium-dependent trajectories. Importantly, most transcriptional features that persisted through prolonged culture were already established by Day 1. Long-term states therefore appear to arise largely through stabilization, amplification or selective extension of an early adaptive response rather than continuous generation of new programs. This interpretation was sharpened by comparing persistent differential expression with persistent HTR departure. Despite widespread and sustained transcriptional changes, only a restricted set of genes remained outside the PHH range across media. Persistent differential expression alone therefore does not establish loss of hepatocyte identity. Instead, culture adaptation redistributed transcriptional priorities toward stress resistance, structural remodeling and altered metabolic demands while leaving most genes within population-level PHH variation. EMT-associated remodeling provided a similar example: prolonged culture, particularly in WE, induced mesenchymal and EMT-associated transcriptional features without uniform loss of epithelial markers, and selected EMT-associated changes were also observed in PWH, where morphology and specialized functions were comparatively preserved. An EMT-associated program can therefore form part of an adapted hepatocyte state without implying complete epithelial-to-mesenchymal conversion.

Transcriptional adaptation was accompanied by measurable metabolic remodeling. Recovery of energy charge together with redistribution of central-carbon and nitrogen metabolites was consistent with re-equilibration of cellular bioenergetic and biosynthetic demands after attachment. Transcript attenuation should not, however, be equated directly with proportional loss of metabolic function. Dall *et al*. reported discordance between mitochondrial transcripts and protein abundance during hepatocyte culture and discussed post-transcriptional regulation and temporal separation of transcript and protein responses as possible explanations ^7^. Likewise, the metabolite profiles observed here support active metabolic adaptation but do not establish pathway flux or causal direction. Isotope tracing and flux analysis will be required to determine how carbon and nitrogen flow contribute to stabilization of culture-adapted states ^16^.

Specialized hepatocyte functions were also modular rather than uniformly coupled to the global transcriptional state. PWH supported the broadest long-term drug-metabolizing profile, yet individual CYP-associated activities followed distinct trajectories and several declined, consistent with previous evidence that CYP isoforms respond differently to hepatocyte culture conditions ^17,18^. Moreover, CYP transcript abundance and metabolic activity were not always concordant. Culture conditions therefore do not preserve an unchanged hepatocyte state; rather, they selectively stabilize functional modules within an adapted state. This distinction helps explain how cultured hepatocytes can remain experimentally useful for drug-metabolism and toxicology studies despite substantial molecular remodeling.

Previous single-cell analysis of human hepatocytes engrafted into FRG-NOD mouse livers identified AKR1B10 induction and enrichment of WNT-, Hedgehog- and cell-cycle-associated programs relative to a normal human liver reference, showing that preservation of core hepatocyte features can coexist with adaptation to a xenogeneic liver environment ^8^. Notably, AKR1B10 was also consistently above the 95th percentile of the PHH reference distribution in cryopreserved HepaSH (Supplementary Table 9), while remaining within the full PHH minimum-to-maximum range. Thus, a transcriptional change identified relative to a reference state can represent a reproducible shift toward the edge of population-level human variation without necessarily extending beyond it.

Several limitations should be considered. The PHH reference comprised cryopreserved commercial hepatocytes with heterogeneous procurement and prefreezing histories and therefore provides an operational population reference rather than a spatially resolved representation of healthy liver. HepaSH cells were not compared in parallel with freshly isolated conventional PHHs from the same donors throughout culture, so some adaptive programs may reflect prior expansion in humanized liver. Bulk RNA sequencing cannot distinguish uniform within-cell changes from shifts in cellular subpopulations, an important limitation given reports of rapid loss of hepatocyte heterogeneity during two-dimensional culture ^7^. The study also measured transcript abundance, selected metabolites and CYP activities rather than protein abundance, metabolic flux, chromatin accessibility or epigenetic state. Finally, two-dimensional culture does not reproduce the multicellular organization, vascular gradients or zonal interactions of intact liver. Integrating population-based references with single-cell, spatial and flux-resolved measurements should refine the interpretation of culture-adapted states.

In conclusion, integrating population-derived reference ranges with temporal molecular and functional measurements provides a framework for interpreting culture-induced states in the context of human variation. A conserved attachment response is followed by an early adaptive checkpoint, after which culture conditions stabilize distinct transcriptional, metabolic and functional trajectories. Most remodeling remains within population-level PHH transcriptional variation, whereas only a limited subset of genes persistently falls outside it. Together, these findings support a model in which human hepatocytes adapt to two-dimensional culture through coordinated state transitions rather than uniform loss of hepatocyte identity.

## Methods

### Human specimens

Thirty-six commercially available cryopreserved primary human hepatocyte (PHH) preparations were obtained from the suppliers listed in Supplementary Table 1. Their use was approved by the ethics committee of the Central Institute for Experimental Medicine and Life Science (CIEM; permit 23-06).

### Preparation of a human hepatocyte recipient model and animal housing

Animal experiments were approved by the CIEM Animal Care Committee (AIA230057 and AIA230058) and conducted in accordance with the CIEM Guide for the Care and Use of Laboratory Animals. Mice were maintained at 23 ± 2 °C and 50 ± 10% humidity on a 12-h light/dark cycle with free access to water and CLEA Rodent Diet CA-1. Human-hepatocyte recipient mice were generated by crossing female heterozygous HSV-tk transgenic NOG (TK-NOG) mice ^19^ with male homozygous human IL-6 transgenic NOG (NOG-hIL-6) mice ^20^. Offspring were genotyped by real-time PCR for HSV-tk using forward primer 5′-CGATTCGCCGCGTTTACG-3′, reverse primer 5′-CGCCGCACTGCAGATA-3′ and probe 5′-FAM-CCGCACCGTATTGGCAA-MGBNFQ-3′, with mouse Gapdh (Mm99999915-g1 VIC-MGB; Thermo Fisher Scientific) as an endogenous control. hIL-6 transgene zygosity was determined by multiplex PCR using hIL-6_F (5′-CCATCCCATAATCAGCCAACGAAC-3′), hIL6WTR854 (5′-CAGAGTTGCAGCTCCAGTGT-3′) and hIL-6_TgR3 (5′-TTGTTGCCGGGAAGCTAGAG-3′); homozygous transgenic and wild-type alleles yielded 554- and 898-bp products, respectively.

### Generation of mice with humanized liver

Adult 7- to 8-week-old TK-NOG-hIL-6 mice ^10^ received Val-ganciclovir (VALIXA Dry Syrup; Tanabe Pharma) in drinking water for 3 days at 0.08 mg/mL for males or 0.25 mg/mL for females. Eight to ten days later, plasma alanine aminotransferase (ALT) and alkaline phosphate (ALP) levels were measured using a Fuji Dri-Chem 7000 analyzer. Mice with ALT values of 400–2,000 U/L received 0.6–1.2 × 10^6^ PHHs in 50 µL Williams’ E medium (WE; Thermo Fisher Scientific) by intrasplenic injection. Engraftment was assessed 5 weeks later from blood butyrylcholinesterase activity (Fuji Dri-Chem 7000), and the human hepatocyte replacement index was estimated from human plasma butyrylcholinesterase activity ^21^. Mice with replacement indices >90% were used as sources of HepaSH cells. For host-sex analysis, PHHs from donors H, AD, L and AE were transplanted into three sex-matched and three sex-mismatched hosts per donor, generating six independent cryopreserved HepaSH preparations per donor among the 29 preparations analyzed.

### Isolation of human hepatocytes from humanized mouse livers

Human hepatocytes (HepaSH cells) were isolated by two-step collagenase perfusion ^22^ with modifications ^23^. Livers were perfused at 37 °C with Liver Perfusion Medium (Thermo Fisher Scientific) for 7 min at 3.5 mL/min, followed by 0.15% collagenase medium containing 333 U/mL collagenase type IV (CLSS4; Worthington), 62.5 U/mL collagenase type IV (C1889; Sigma-Aldrich), 143 mM NaCl, 6.6 mM KCl, 4.8 mM CaCl2 and 10 mM HEPES (pH 7.4) for 4 min at 2.5 mL/min. Dissociated cells were passed through 100-µm filters, washed in ice-cold Recovery medium (1% FBS in PBS), and counted by trypan blue exclusion using a Countess 3 automated cell counter. Cells were used freshly (Fr), stored for 16 h on ice at 10^7^ viable cells/mL in Belzer UW Cold Storage Solution (non-cryopreserved cold-preserved; NCp), or cryopreserved at 10^7^ cells/mL in Bambanker Direct medium (NIPPON Genetics) using a controlled-rate freezing container before transfer to liquid nitrogen (Cp).

### Flow cytometry validation of hepatocyte purity

Human and mouse cells were quantified by flow cytometry using anti-HLA (clone G46e2.6; BD Biosciences) and anti-mouse H-2Kd (clone SF1-1.1; BD Biosciences) antibodies on a BD FACSAria. Viability was assessed with 2 µg/mL propidium iodide in PBS ^24^. Samples with viability ≥80% and mouse-cell contamination <5% were used. Sample-level purity data are provided in Supplementary Table 1.

### Hepatocyte culture

NCp HepaSH cells were diluted in ice-cold Recovery medium, centrifuged at 200 × g for 2 min at 4 °C, and dead cells were removed by centrifugation through Separation medium containing 27% (v/v) Percoll PLUS in HBSS/WE medium. Viable cells were resuspended at 10^6^ cells/mL in WE medium supplemented with 10% FBS, 100 U/mL penicillin, 100 µg/mL streptomycin and 5 µg/mL insulin. For RNA-seq, ATP measurement and morphology, cells were seeded on collagen I-coated 96-well plates at 5 × 10^4^ cells/well in 100 µL; for drug-metabolism assays, cells were seeded on collagen I-coated 24-well plates at 5 × 10^5^ cells/well in 500 µL. Cultures were maintained at 37 °C and 5% CO2. Four hours after seeding, medium was replaced with WE, Williams’ E medium with Primary Hepatocyte Maintenance Supplements (CM; Thermo Fisher Scientific), MIL222 hepatocyte incubation medium (MIL; Biopredic International), or Cellartis Power Primary HEP medium (PWH; Takara Bio), and subsequently changed on Days 1, 3, 5, 7, 9, 11 and 13. Phase-contrast images of cultured hepatocytes were acquired using an EVOS FL Cell Imaging System (Thermo Fisher Scientific).

### Quantification of intracellular ATP levels

Intracellular ATP was measured in at least three biological replicates per group using CellTiter-Glo 2.0 (Promega) at attachment and on Days 1, 4, 6 and 14. Culture medium was replaced with 50 µL unsupplemented Williams’ E medium, an equal volume of CellTiter-Glo reagent was added, and cells were lysed for 2 min at 300 rpm and incubated for 10 min at room temperature. Luminescence was measured using an EnSpire 2300 Multilabel Reader (PerkinElmer), and ATP per well was calculated from an ATP standard curve.

### RNA isolation

Fresh (Fr), NCp and Cp HepaSH suspensions, PHHs, attached HepaSH cells and cells cultured for 1, 4, 6 or 14 days were processed for RNA isolation. Dead cells were removed using Separation medium where applicable. Total RNA was isolated with TRIzol (Thermo Fisher Scientific), using 50,000 viable suspension cells or direct lysis of cultured wells. RNA concentration and RNA integrity number equivalent (RINe) were assessed in 25 representative samples using an Agilent 4200 TapeStation; the mean RNA concentration was 9,953 pg/µL and all assessed samples had RINe >6.3.

### Multiplexed bulk RNA sequencing using Quartz-Seq2

Transcriptome libraries were prepared using Quartz-Seq2 ^25^, modified for bulk RNA sequencing as described previously ^26^. Purified total RNA from each sample was used as an independent input; sample and molecular barcodes enabled multiplexing and transcript counting. One microliter of RNA, diluted to an average target concentration of 1,072 pg/µL, was processed using previously described barcode sequences ^25^. Libraries were sequenced on a NextSeq 2000 (Illumina) with 24-cycle Read 1 and 101-cycle Read 2.

### Read processing and generation of the digital expression matrix

Sequence data were processed using the Quartz-Seq2 workflow ^25^ with modifications. BCL files were converted with bclconvert v4.0.3, Read 2 was trimmed to 98 bp with FASTX-Toolkit v0.0.14, and sample and molecular barcodes were extracted using Picard tools v1.134 and Drop-seq tools v1.0. FASTQ files were converted to BAM with FastqToSam, low-quality barcode reads were removed with Drop-seq tools, and the files were reconverted to FASTQ with SamToFastq. Reads were aligned to GRCh38.p13 with STAR v2.5.1b using GENCODE v42 annotation; aligned records were processed with Picard SortSam/MergeBamAlignment and Drop-seq TagReadWithGeneExon. Sample-barcode errors were corrected with a custom Python 3.10.6 program by matching each barcode to designed sequences allowing up to two substitutions, insertions or deletions. Gene-level transcript counts were generated with Drop-seq DigitalExpression.

### RNA-seq preprocessing and iDEP analysis

The resulting matrix contained counts for 36,097 genes across 330 samples. Genes with a maximum raw count <3 across all samples were removed, yielding 15,796 genes for import into iDEP v2.4.2 ^27^. All Day 14 MIL samples (n = 15) were excluded from downstream transcriptomic analyses because extensive cell detachment affected this condition; five also showed markedly reduced sequencing depth. For each iDEP analysis, genes with raw counts <3 in all samples included in that comparison were additionally removed; thus, the number of retained genes varied by analysis. PCA, hierarchical clustering, sample-tree analysis and heatmaps were generated in iDEP. Differential expression was assessed with DESeq2 using absolute fold-change ≥2 and FDR <0.1. Gene Ontology biological-process enrichment was performed in iDEP, and transcription-factor target enrichment was evaluated by PGSEA using the TF.Target.TFact collection. Hallmark enrichment was assessed with pre-ranked GSEA against the MSigDB Hallmark collection for Day 1-to-Day 14 changes in each medium; gene sets containing 5–2,000 genes were tested, with FDR-adjusted P <0.1 considered significant and no gene-level significance or fold-change filter applied before ranking.

### Human Transcriptional Range, Out-of-Range analysis, and external visualization

Normalized expression values exported from iDEP for the fixed set of 15,796 genes were used for Human Transcriptional Range (HTR) and Out-of-Range analyses without additional comparison-specific filtering. For each gene, the minimum and maximum normalized expression values across 36 cryopreserved PHH donors defined the HTR. Values above the PHH maximum or below the PHH minimum were classified as upper or lower Out-of-Range, respectively; where indicated, the PHH 5th–95th percentile interval was used as a more restrictive reference. Out-of-Range counts, expression profiles and selected heatmaps were generated from the same 15,796-gene matrix and visualized in GraphPad Prism v11.0.2. To evaluate the effect of reference-population size on HTR coverage, PHH donors were repeatedly subsampled without replacement from the fixed 15,796-gene normalized-expression matrix. Gene-specific minimum-to-maximum ranges were calculated using 5, 10, 15, 20, 25, 30, 35 or 36 donors and applied to 29 HepaSH suspension samples. For held-out validation, one PHH donor excluded from each reference set was evaluated against the corresponding HTR. The procedure was repeated 1,000 times, and coverage was summarized as the median and 2.5th–97.5th percentiles across iterations. Analyses were performed in Python 3.12 using NumPy 2.1.3 and pandas 2.2.3.

### Preparation of hepatocyte samples for metabolomic analysis

Freshly isolated HepaSH strain E cells were stored for 16 h on ice in HypoThermosol FRS (STEMCELL Technologies), dead cells were removed using Separation medium, and viable cells were resuspended in WE medium. Samples comprised suspension cells (S), attached cells at 4 h (0 h after attachment), and cells cultured for a further 4, 8 or 24 h in WE medium, with four replicate cultures per state. For adherent samples, 10^7^ cells were seeded per collagen I-coated 100-mm dish. For metabolite extraction, suspension cells (10^7^ cells) were washed with PBS and ice-cold 5% mannitol and centrifuged at 400 × g for 1 min at 4 °C. Adherent cultures were placed on ice, medium was removed, and cells were washed twice with 5 mL ice-cold 5% mannitol. Both sample types were extracted with 500 µL ice-cold methanol containing internal standards (approximately 200 µM 2-(N-morpholino) ethanesulfonic acid, 200 µM L-methionine sulfone and 1 µM sodium D-camphor-10-sulfonate); adherent cells were collected with a cell lifter. Extracts were mixed with 250 µL ultrapure water and sonicated in an ice-water bath for two 30-s cycles separated by 30 s. After clarification by centrifugation for 10 min at 4 °C (13,000 × g for suspension cells and 9,100 × g for adherent cells), the insoluble pellets were retained at −80 °C for protein determination. Supernatants were extracted with 500 µL chloroform and centrifuged at 20,400 × g for 15 min at 4 °C. The aqueous phase was passed through 5-kDa molecular-weight-cutoff filters (UltrafreeMC-PLHCC; Human Metabolome Technologies) at 10,000 × g for 90 min at 4 °C, stored at −80 °C, lyophilized and reconstituted in water containing 3-aminopyrrolidine and trimesate (200 mM each).

### Metabolite measurement by CE–MS

CE–TOF–MS was performed as previously described ^28–30^ using an Agilent G7100A capillary electrophoresis system coupled to an Agilent 6530 Q-TOF mass spectrometer. Cationic metabolites were separated in a fused-silica capillary (50 µm i.d., 100 cm) filled with 1 M formic acid; approximately 3 nL was injected at 50 mbar for 3 s, separation was performed at 30 kV and detection used positive-ion ESI–MS at 4.0 kV. Anionic metabolites were separated in a SMILE (+) capillary (50 µm i.d., 100 cm; Nacalai Tesque) containing 50 mM ammonium acetate (pH 8.5); approximately 30 nL was injected at 50 mbar for 30 s, separation was performed at −30 kV and detection used negative-ion ESI–MS at 3.5 kV. Mass spectra were acquired over m/z 50–3,000. Data were processed with MasterHands (Human Metabolome Technologies); metabolites were identified by m/z and corrected migration time, and absolute concentrations were calculated from authentic-standard calibration curves with internal and external standard normalization.

### Measurement of drug-metabolizing enzyme activities using substrate cocktail

Drug-metabolizing activities were measured with the Xenomix 1S 14-substrate cocktail (SL41QC02; Starlight); substrates and associated reactions are listed in Supplementary Table 33. The functional experiment used a HepaSH strain E preparation recovered from a humanized-liver mouse distinct from that used for the strain-matched transcriptomic experiment. Suspension cells were adjusted to 5 × 10^5^ cells/mL in MEM containing 5 mM HEPES (pH 7.6); 995 µL cell suspension was preincubated for 5 min at 37 °C and reactions were initiated with 5 µL Xenomix 1S. For adherent cultures, cells were washed twice with PBS and overlaid with 500 µL MEM/5 mM HEPES; cells and a 1:100 cocktail dilution were preincubated separately for 5 min at 37 °C before addition of 500 µL cocktail. Both formats therefore used a final 1:200 cocktail dilution in a 1-mL reaction volume. Incubations were performed at 37 °C with agitation at 90 rpm. Aliquots (30 µL) were collected at 5, 10, 15, 20, 30, 45, 60 and 75 min and mixed with 30 µL ice-cold acetonitrile. After centrifugation, supernatants were stored at −20 °C for LC–MS/MS. Cells were lysed using CelLytic MT Cell Lysis Reagent (Sigma-Aldrich), and cellular protein was quantified using the TaKaRa BCA Protein Assay Kit (Takara Bio) and an EnSpire 2300 Multilabel Reader (PerkinElmer).

### LC–MS/MS analysis and calculation of intrinsic clearance

Probe metabolites were quantified using an API 5500 QTRAP LC–MS/MS system (SCIEX) coupled to a Nexera UHPLC system (Shimadzu). Matrix-matched calibration standards (0.0005–2 µM) were prepared from the Xenomix 1M metabolite cocktail (SL41QC03; Starlight). Separation used an XSelect HSS T3 column (2.5 µm, 2.1 × 75 mm; Waters) at 35 °C and 0.5 mL/min with water containing 0.1% formic acid and 2 mM ammonium formate (A) and acetonitrile (B): 5–50% B, 0–3.0 min; 50–90% B, 3.0–3.5 min; 90% B, 3.5–5.0 min; followed by re-equilibration. Metabolites were detected by multiple-reaction monitoring. Negative-ion mode was used for 4′-hydroxymephenytoin, 7-hydroxycoumarin, 6-hydroxychlorzoxazone, chlorzoxazone-O-glucuronide and 4′-hydroxydiclofenac; all others were measured in positive-ion mode. MRM transitions (m/z) were 152→110 (acetaminophen), 161→133 (7-hydroxycoumarin), 256→139 (hydroxybupropion), 328→283 (N-desethylamodiaquine), 310→266 (4′-hydroxydiclofenac), 233→190 (4′-hydroxymephenytoin), 258→157 (dextrorphan), 184→120 (6-hydroxychlorzoxazone), 360→164 (chlorzoxazone-O-glucuronide), 305→269 (6β-hydroxytestosterone), 445→204 (O-desmethylastemizole), 584→476 (T5-NO), 329→138 (7-hydroxygranisetron), 441→150 (norverapamil) and 345→284 (dehydronifedipine). Ion-source settings were curtain gas 35, collision gas 9, source temperature 550 °C, gases 1 and 2 at 50, and IonSpray voltage 5,500 V in positive mode or −4,500 V in negative mode.

Apparent intrinsic clearance (CLint) was estimated from metabolite formation according to the Xenomix procedure. Metabolite concentrations were obtained from calibration curves and corrected for sample dilution. For each reaction, residual substrate concentration was estimated as the known initial substrate concentration minus measured metabolite concentration, assuming 1:1 molar conversion. For chlorzoxazone, 6-hydroxychlorzoxazone and chlorzoxazone-O-glucuronide were summed before estimating residual substrate. This calculation assumes that the measured metabolites account for the monitored pathway without substantial further metabolism or loss during the incubation period. The natural logarithm of estimated residual substrate concentration was regressed against time using measurements from 5–75 min. The apparent first-order rate constant was obtained from the negative slope, and CLint was calculated from this rate constant, incubation volume and cellular protein content and expressed as µL/min/mg protein. Quantitative CLint required at least three quantifiable post-initiation time points, a negative slope and R² ≥0.64; estimates failing these criteria were classified as not estimable (NE) rather than zero. CLint therefore represents apparent clearance through the monitored metabolic reaction rather than total parent-substrate clearance. Testosterone 6β-hydroxylation CLint was not reliably estimated because no clear time-dependent 6β-hydroxytestosterone formation was observed.

### Statistical analysis

Statistical analyses were performed in GraphPad Prism v11.0.2. Experimental units, replicate numbers and statistical tests are specified in the corresponding figure legends. Ordinary one-way ANOVA followed by Dunnett’s multiple-comparisons test was used for comparisons with a defined control condition. For analyses involving culture medium and culture day as two factors, two-way repeated-measures ANOVA was performed with HepaSH strain as the matched factor, followed by Šídák’s multiple-comparisons test for within-medium comparisons between Day 1 and Day 14. Sphericity was not assumed, and the Geisser–Greenhouse correction was applied where applicable. All pairwise statistical comparisons were two-sided. P < 0.05 was considered statistically significant. Transcriptomic significance criteria are described above.

## Data availability

The RNA-sequencing data generated during this study have been deposited in the Gene Expression Omnibus (GEO) under accession code GSE350733. The dataset is currently held private pending publication and will be made publicly available upon publication. Additional data supporting the findings of this study are available in the main text and Supplementary Materials. Research materials are available from the corresponding author upon reasonable request.

## Code availability

Custom Python code used for the repeated PHH donor-subsampling analysis underlying Extended Data Fig. 3 has been deposited as a private draft in Zenodo and will be made publicly available upon publication.

## Acknowledgments

We thank Noriko Suzuki, Kohei Nakazono, Yao Yoneda, Takaya Honma, Hiroaki Kato, and Yasuhiko Ando for their technical help. The authors also extend their gratitude to Yasuyuki Ohnishi for his valuable advice.

## Author contributions

H.S., Y.H., S.U., H.K. and Y.K. conceived the study. Y.H. prepared the human hepatocytes from chimeric (humanized liver) mice. Y.H. and S.U. performed the cell culture experiments and RNA sample collection. Y.S., I.F., M.F. and D.H. performed the bulk RNA sequencing analysis. H.S., Y.S., I.F., M.F. and D.H. performed the computational analysis. T.H. and M.S. contributed to the metabolome analyses. S.U. performed the drug metabolism experiments. H.S., Y.H., S.U. and M.S. wrote the manuscript. All the authors discussed the results and commented on the manuscript.

---

**Extended Data Fig. 1.**
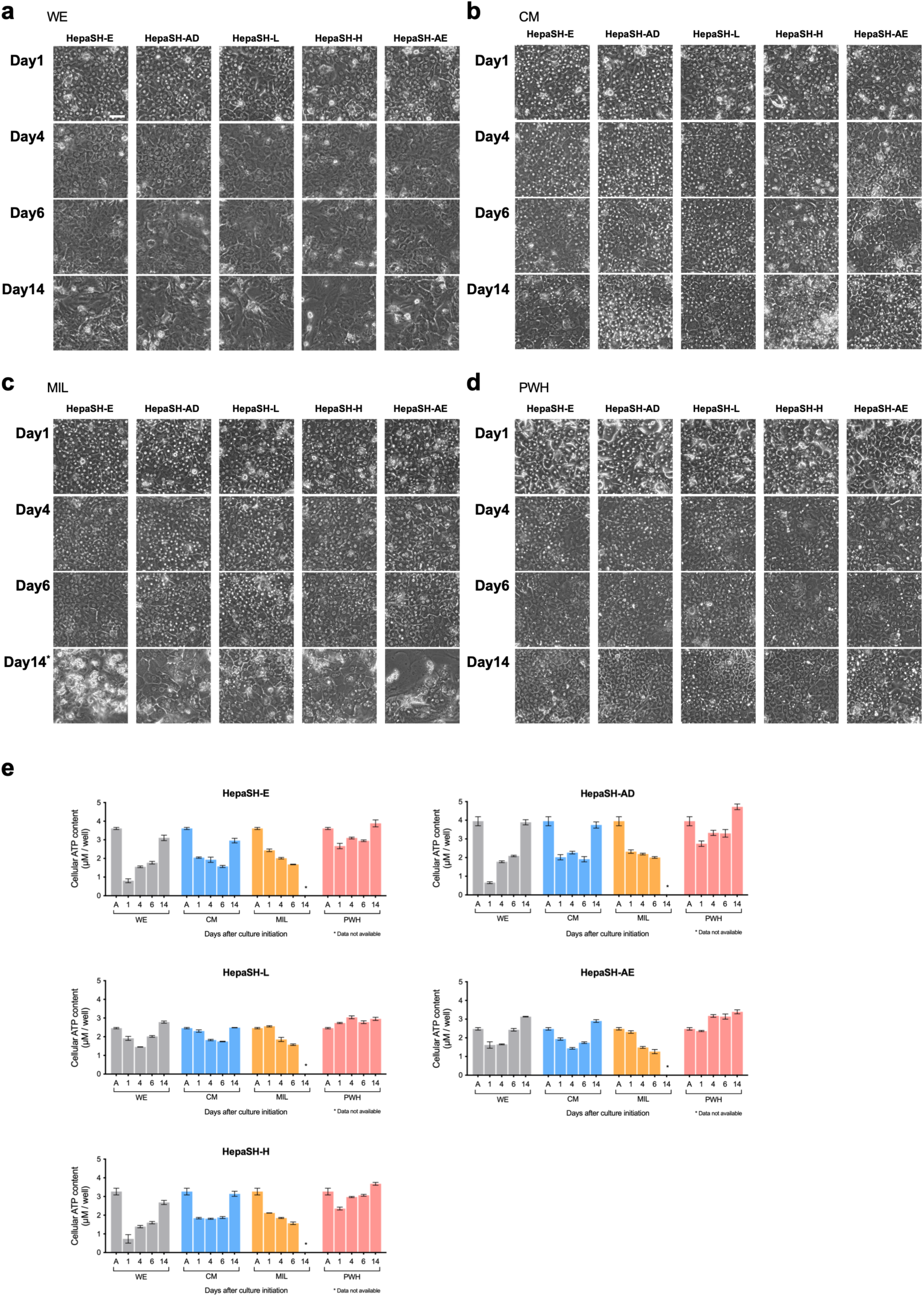
Morphological and bioenergetic adaptation to 2D culture. **a–d,** Representative phase-contrast images of five HepaSH donor strains cultured for up to 14 days in WE (a), CM (b), MIL (c) or PWH (d) medium. Scale bar, 100 µm. Extensive detachment occurred in MIL at Day 14; all Day 14 MIL samples were excluded from transcriptomic analyses, with five showing markedly reduced sequencing depth. **e**, Cellular ATP content during long-term culture of the five HepaSH strains under each medium condition.

**Extended Data Fig. 2.**
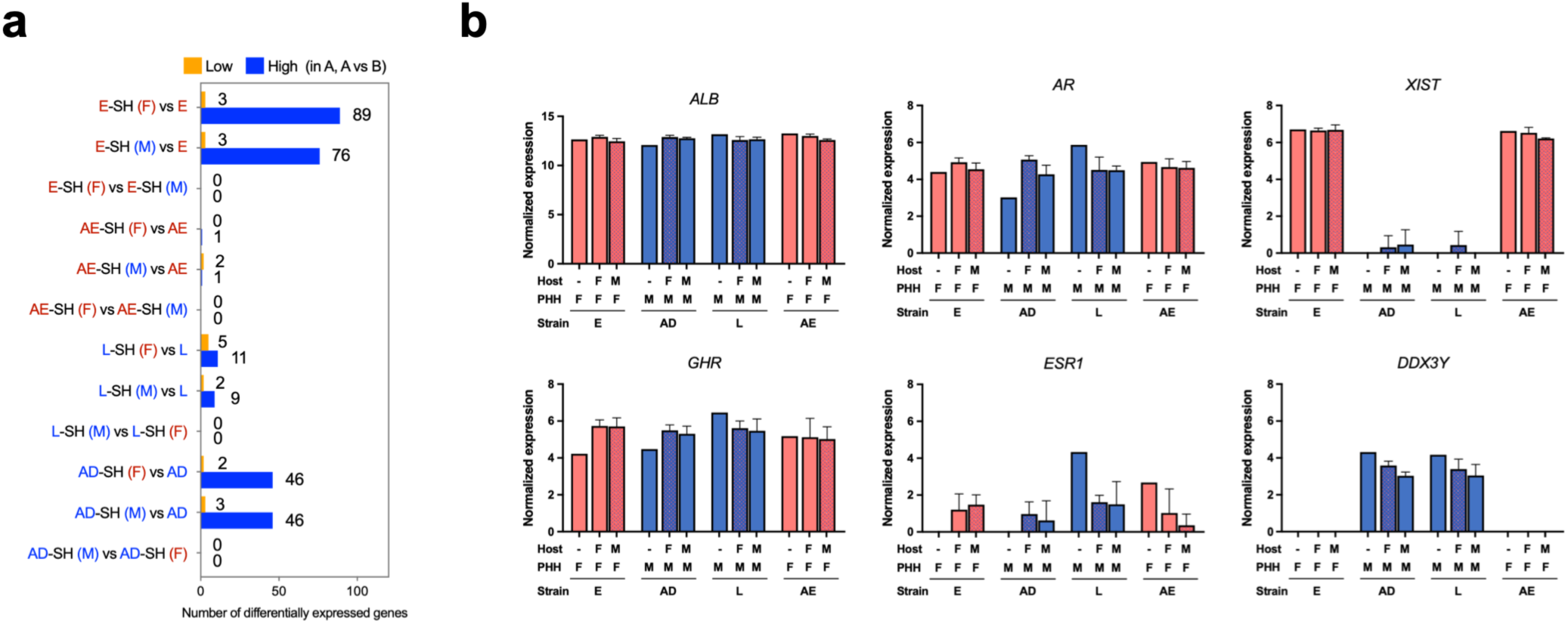
Donor sex, but not host sex, determines sex-associated transcriptional signatures. **a**, Numbers of differentially expressed genes (DEGs) in donor-matched PHH–HepaSH comparisons and between HepaSH cells generated from the same PHH donor in male and female host mice. Donor sex is indicated by label color and host sex in parentheses. DEGs were defined by FDR < 0.1 and absolute fold-change ≥ 2 (Supplementary Table 4). **b**, Expression of representative sex-associated genes in HepaSH cells generated from the same donor in male or female hosts. Sex-associated expression patterns reflected donor rather than host sex.

**Extended Data Fig. 3.**
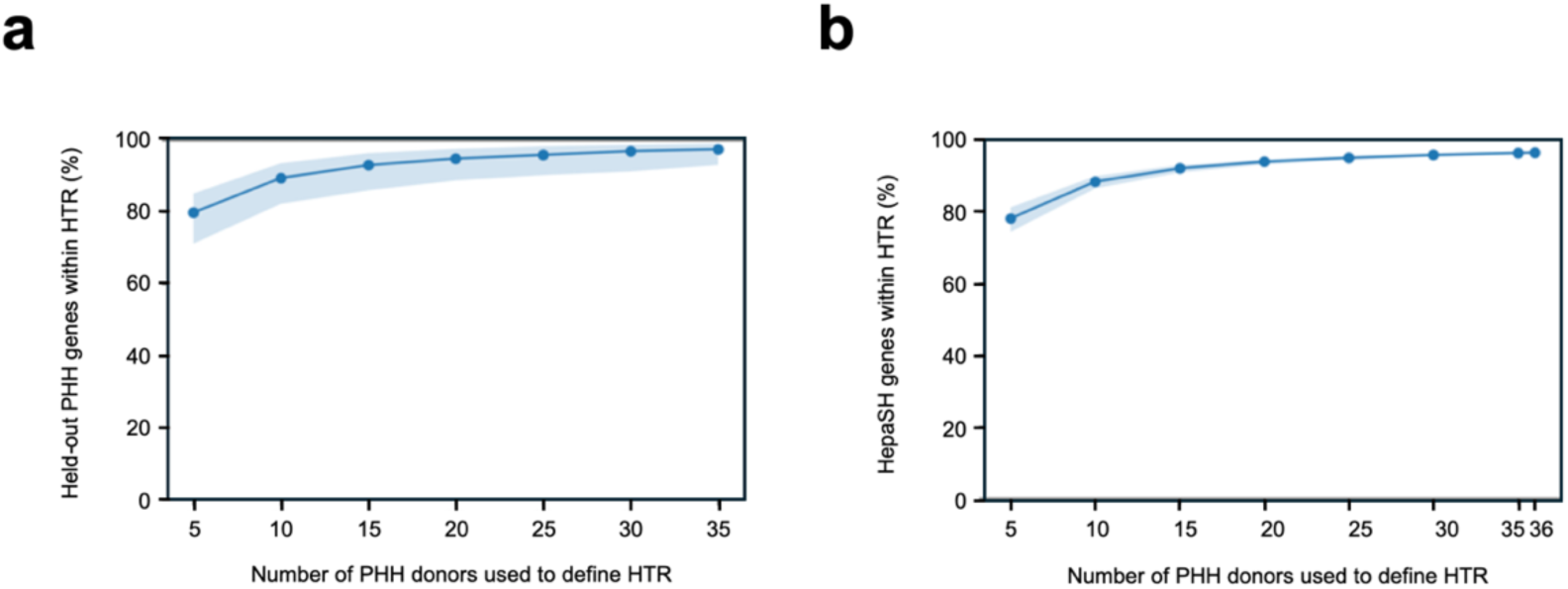
Effect of PHH donor number on Human Transcriptional Range coverage. **a**, Coverage of held-out PHH gene-expression states by HTRs defined from increasing numbers of PHH donors. Donors were randomly subsampled without replacement, gene-specific minimum-to-maximum ranges were calculated, and one excluded PHH donor was evaluated against each HTR. The maximum reference size was 35 donors because one donor was required for held-out evaluation. **b,** Coverage of 29 HepaSH suspension samples using the same subsampled HTRs. For the full 36-donor reference, 96.4% of HepaSH gene-expression states fell within the HTR. Analyses were repeated 1,000 times. Points indicate medians and shaded areas the 2.5th–97.5th percentiles across iterations.

**Extended Data Fig. 4.**
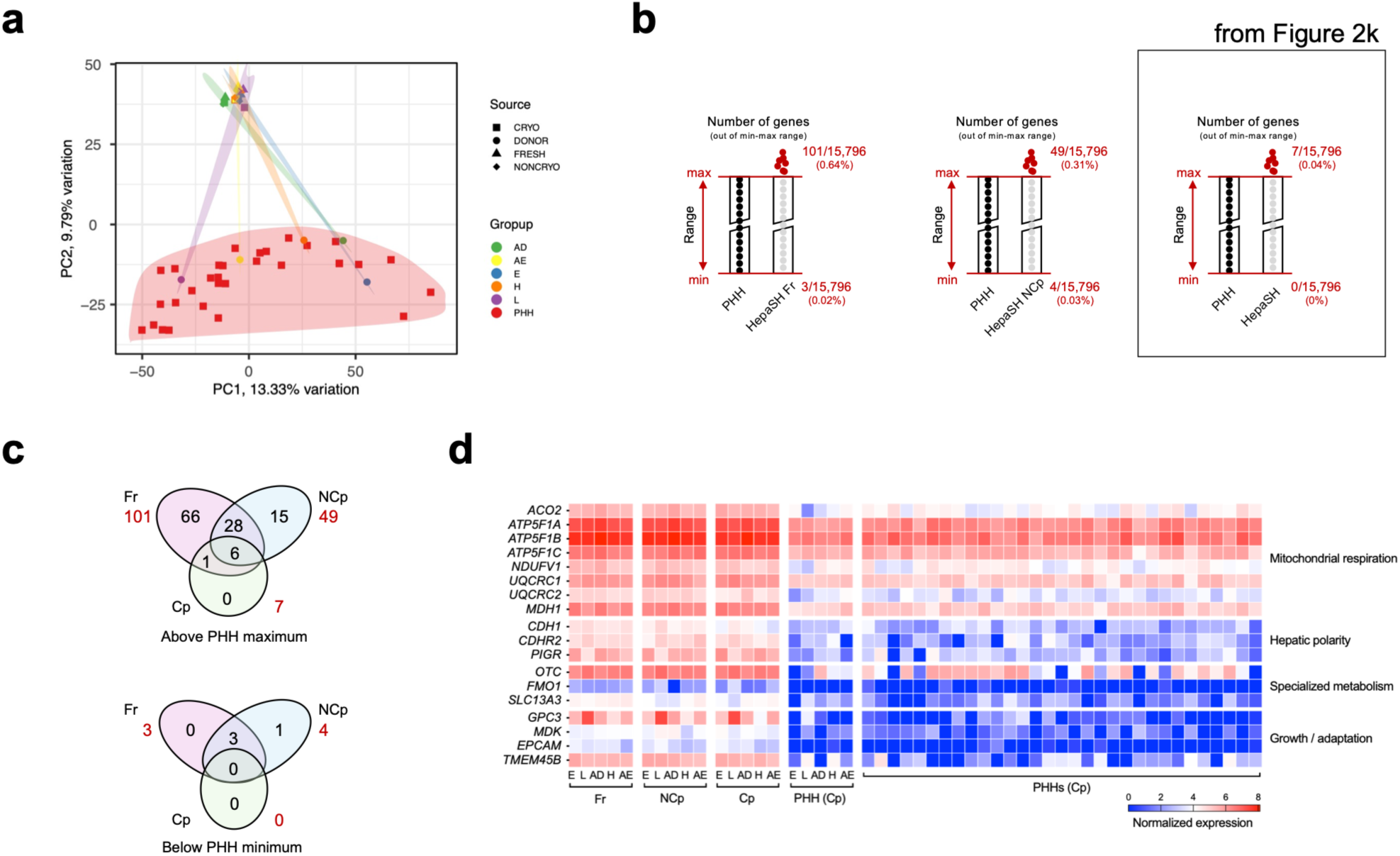
Preservation alters the extent of HepaSH transcriptional states. **a**, PCA of PHHs and HepaSH cells analyzed as fresh (Fr; n = 5), non-cryopreserved cold-preserved (NCp; n = 5) or cryopreserved (Cp; n = 29) preparations. **b**, Numbers of genes above the PHH maximum or below the PHH minimum in Fr, NCp and Cp HepaSH cells (Supplementary Table 10). **c**, Overlap of out-of-range genes among the three preservation states. **d**, Expression profiles of representative genes showing preservation-dependent changes relative to the Human Transcriptional Range (Supplementary Table 11).

**Extended Data Fig. 5.**
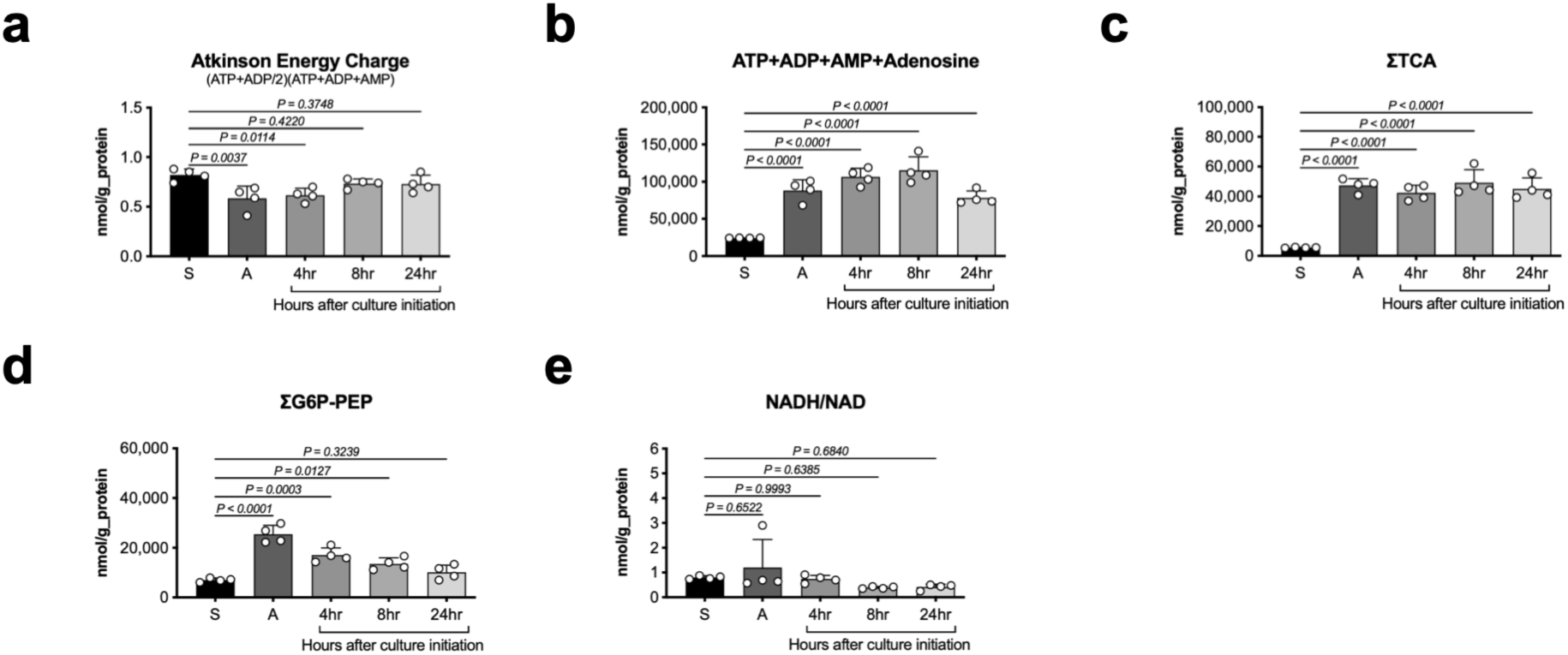
Early bioenergetic and central-carbon adaptation after attachment. **a**, Atkinson energy charge. **b**, Total adenine nucleotide pool (ATP + ADP + AMP + adenosine). **c**, Intracellular NADH/NAD ratio. **d**, Total abundance of tricarboxylic acid (TCA) cycle intermediates. **e**, Total abundance of metabolites from glucose-6-phosphate to phosphoenolpyruvate (G6P–PEP). Measurements were obtained from non-cryopreserved suspension HepaSH cells (S), attached cells (0 h), and cells cultured for 4, 8 and 24 h in WE medium. Data are mean ± s.d. with individual values from four replicate cultures per state (n = 4 wells). Statistical significance was assessed by ordinary one-way ANOVA followed by Dunnett’s multiple-comparisons test using the suspension state as control; multiplicity-adjusted P values are shown.

**Extended Data Fig. 6.**
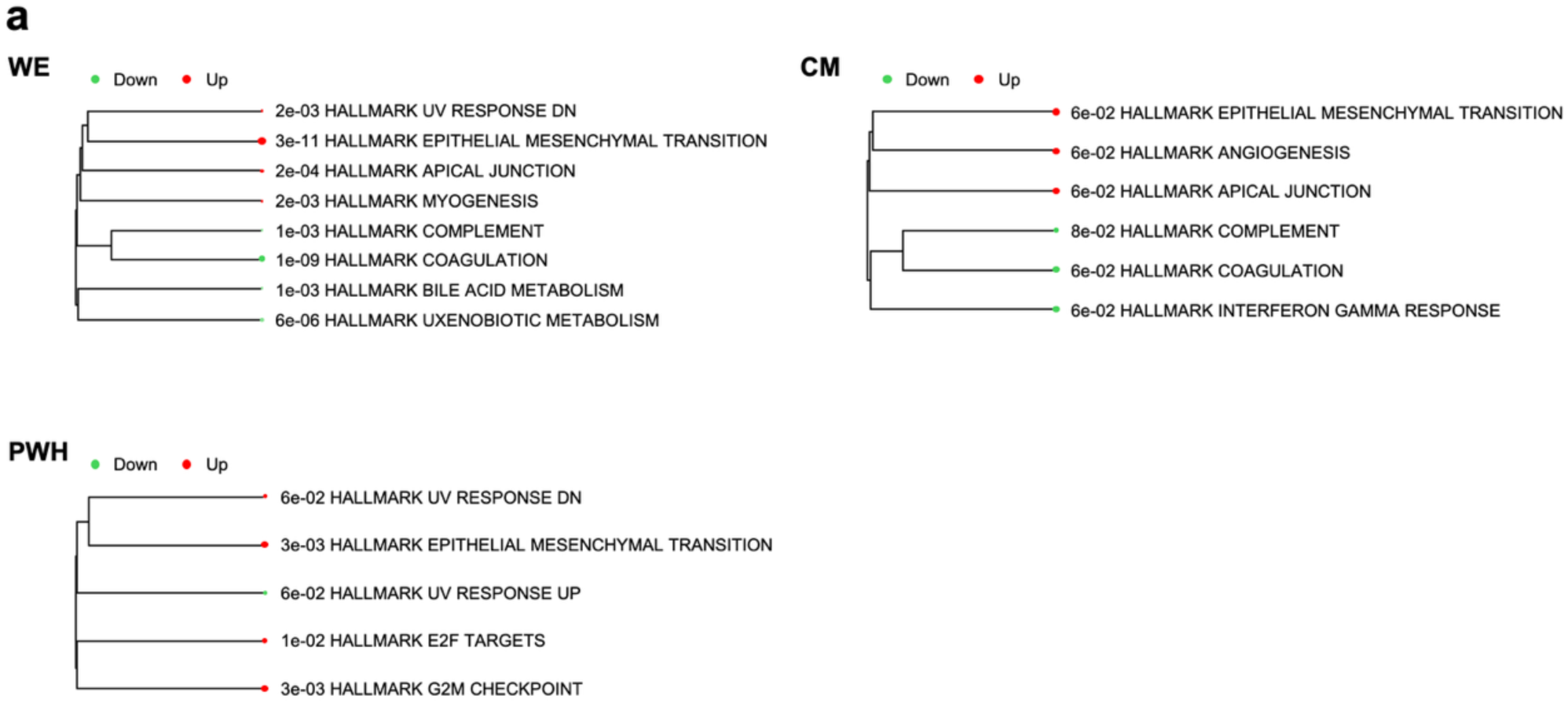
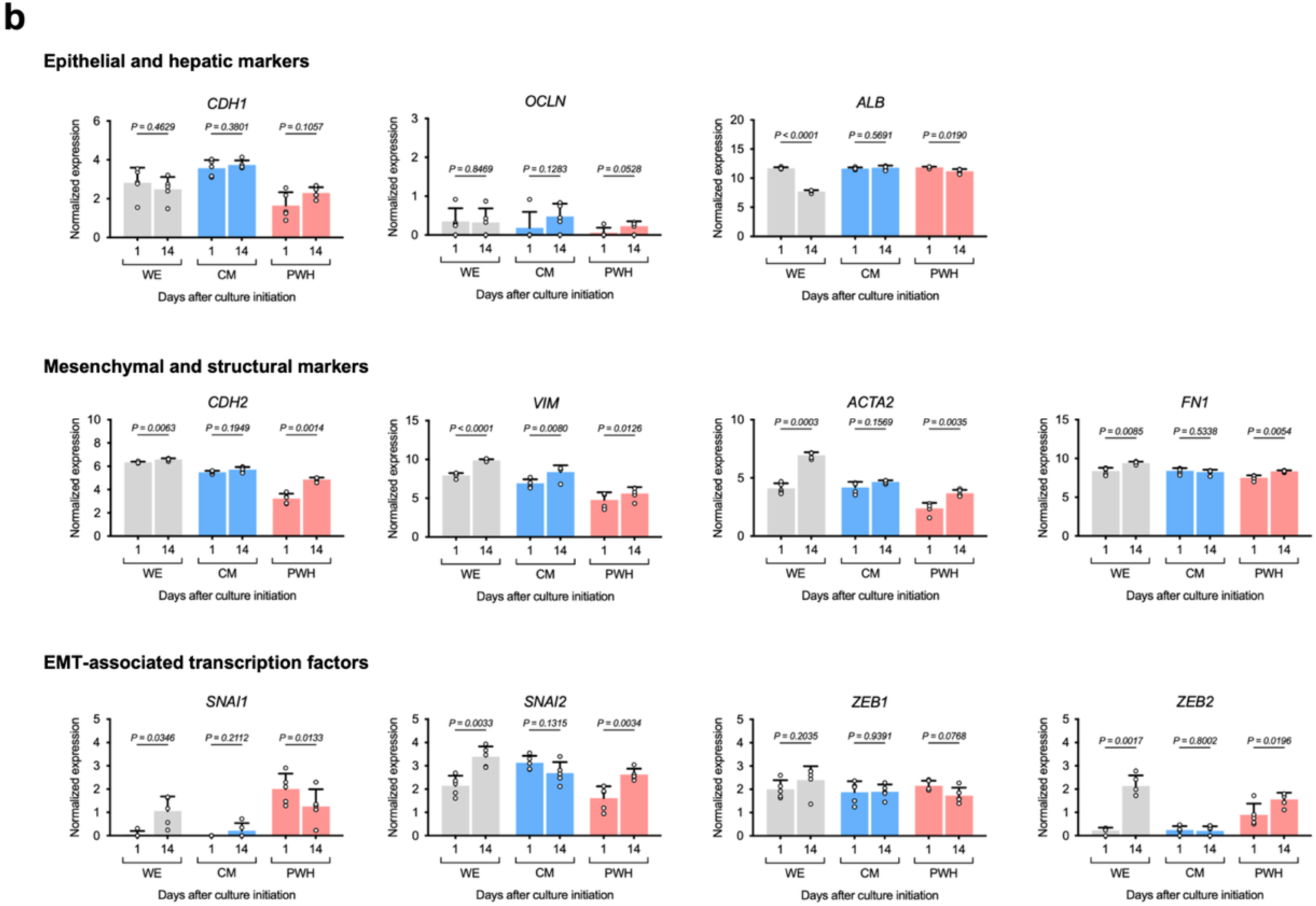
Medium-dependent EMT-associated remodeling during long-term culture. **a**, Hallmark gene-set enrichment analysis of transcriptional changes between Day 1 and Day 14 in HepaSH cells cultured in WE, CM or PWH medium. Gene sets enriched among genes increased at Day 14 are shown in red and those enriched among genes decreased at Day 14 in green; numbers indicate FDR-adjusted P values. **b**, Normalized expression of representative epithelial and hepatic markers (*CDH1*, *OCLN* and *ALB*), mesenchymal and structural markers (*CDH2*, *VIM*, *ACTA2* and *FN1*), and EMT-associated transcription factors (*SNAI1*, *SNAI2*, *ZEB1* and *ZEB2*) in HepaSH cells cultured in WE, CM or PWH medium for 1 or 14 days. Three replicate culture wells from each of five donor-derived HepaSH strains were averaged within each medium and time point, and strain means were analyzed (n = 5 strains). Data are mean ± s.d. with individual strain means shown. Statistical significance was assessed by two-way repeated-measures ANOVA with medium and culture day as factors and HepaSH strain as the matched factor, followed by Šídák’s multiple-comparisons test comparing Day 1 and Day 14 within each medium. Multiplicity-adjusted two-sided P values are shown.

**Extended Data Fig. 7.**
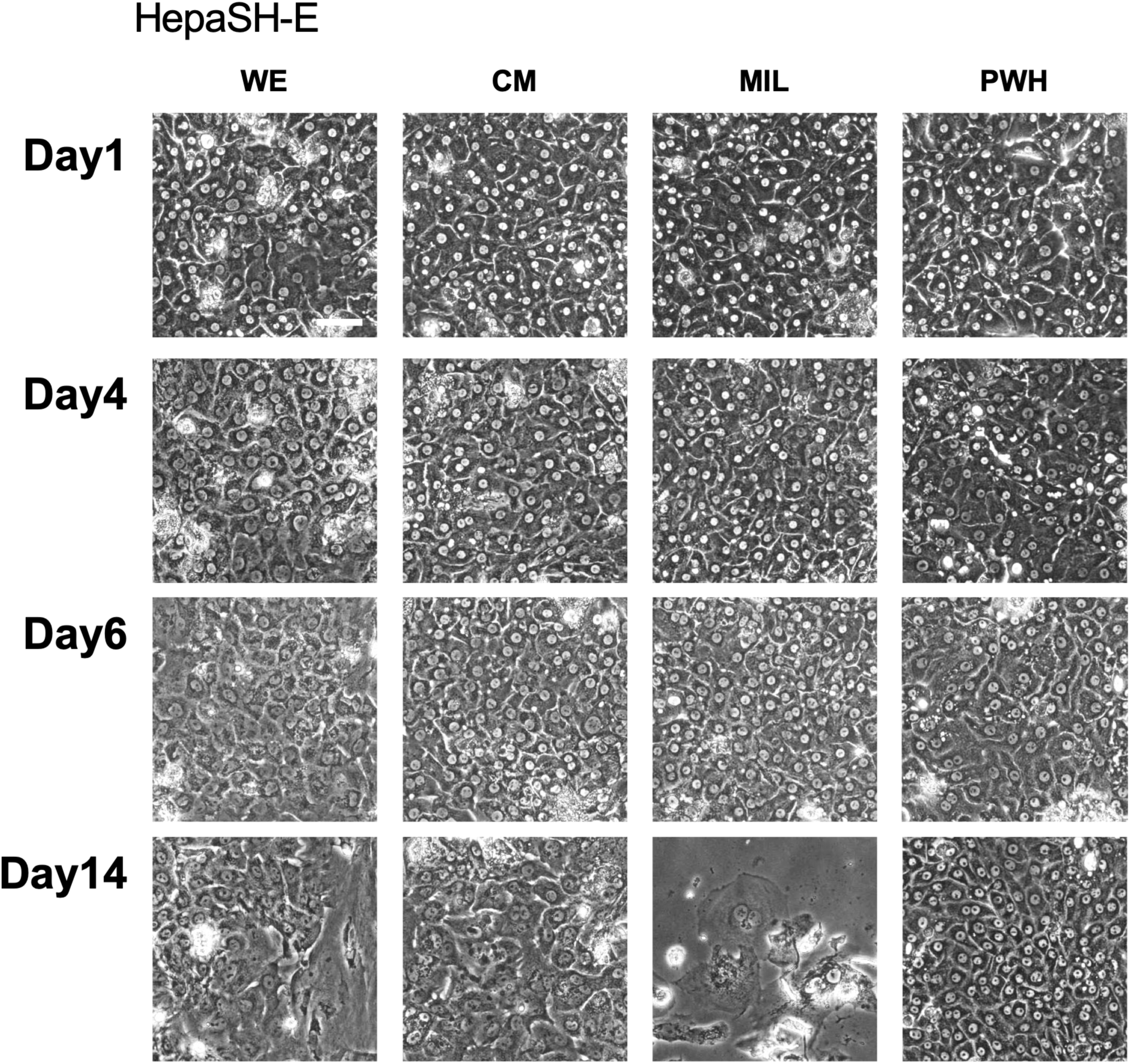
Morphology in the independent drug-metabolism experiment. Representative phase-contrast images of HepaSH strain E cultured for 1, 4, 6 or 14 days in WE, CM, MIL or PWH medium in the independent experiment used for Fig. 8. This HepaSH preparation was recovered from a humanized-liver mouse distinct from that used for the transcriptomic culture experiment. MIL cultures showed extensive detachment at Day 14, independently reproducing the phenotype observed in Extended Data Fig. 1. Scale bar, 100 µm.

**Extended Data Fig. 8.**
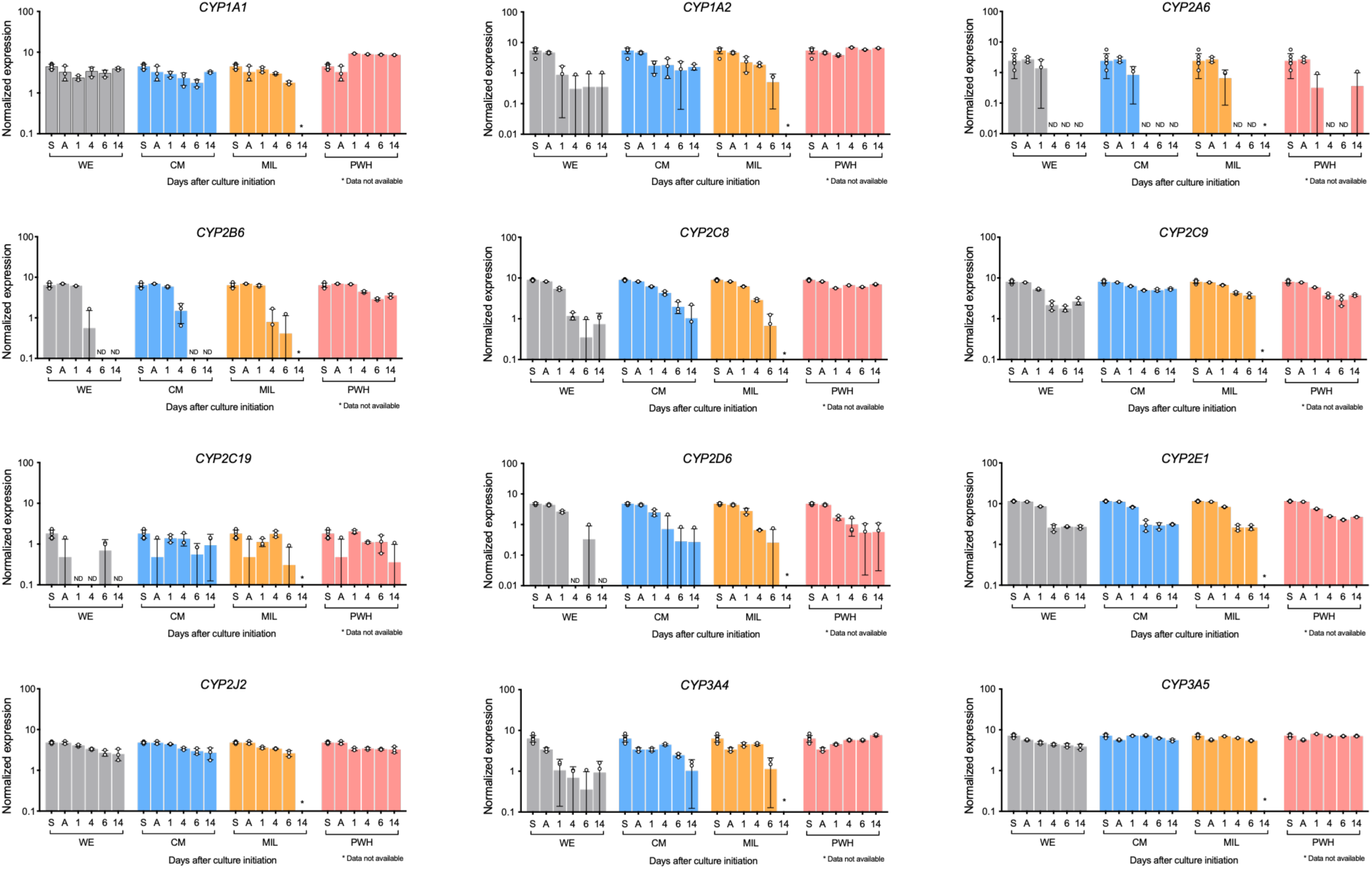
CYP expression trajectories during culture. The normalized expression of CYP genes corresponding to the metabolic reactions assessed in Fig. 8 was measured by bulk RNA sequencing in HepaSH strain E before plating (Suspension; S), after attachment (A), and after 1, 4, 6 or 14 days of culture in WE, CM, MIL or PWH medium. The transcriptomic and functional experiments used the same donor-derived HepaSH strain but independent preparations recovered from separate humanized-liver mice. Data are mean ± s.d. with individual values for cryopreserved suspension samples (n = 7) and attached or cultured states (n = 3 per state). ND, not detected. Day 14 MIL data were excluded because extensive cell loss resulted in insufficient RNA-sequencing quality (Extended Data Fig. 1).

**Supplementary Fig. 1.**
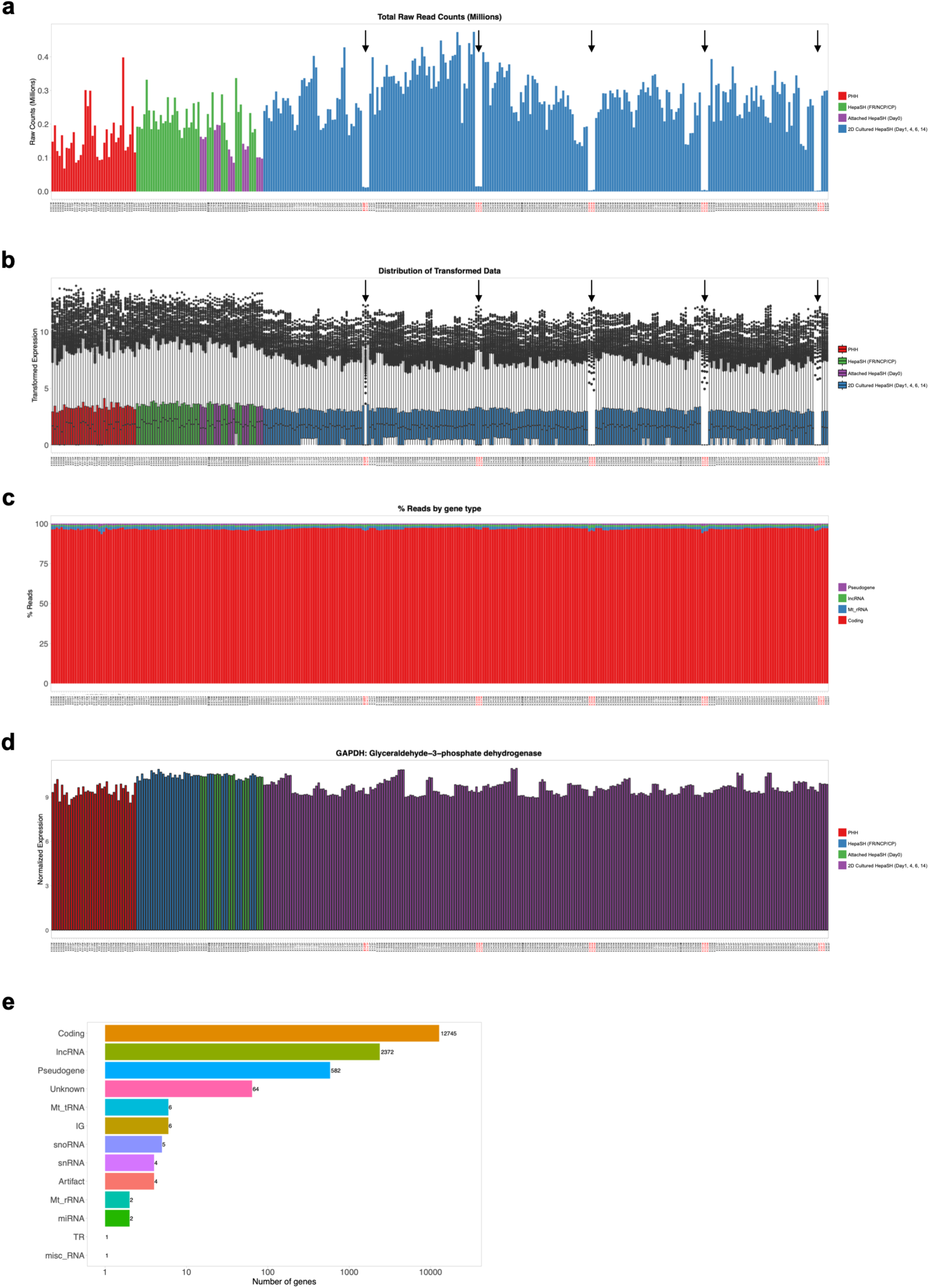
Quality-control metrics for RNA-sequencing datasets. **a**, Total raw sequencing read counts across all RNA-seq samples. Arrows indicate five Day 14 MIL samples with markedly reduced sequencing depth. **b**, Distribution of transformed gene-expression values across samples; the same Day 14 MIL samples are indicated by arrows. **c**, Composition of mapped reads by transcript biotype, including protein-coding genes, pseudogenes, long noncoding RNAs and mitochondrial rRNAs. **d**, Normalized GAPDH expression across samples. **e**, Annotation of mapped reads by transcript feature category. All Day 14 MIL samples (n = 15) were excluded from downstream transcriptomic analyses because extensive cell detachment affected the condition as a whole.

